# Shared spatial patterns of glutamate- and GABA-enriched functional connectivity alterations in autism

**DOI:** 10.64898/2026.12.16.774458

**Authors:** Abinaya Vairam, Jeet Agnihotri, Lucina Uddin, Dipanjan Roy

**Author notes:** **Corresponding author:** Dipanjan Roy.

## Abstract

Autism spectrum disorder (ASD) is neurobiologically heterogeneous, and excitation–inhibition accounts implicate glutamatergic and GABAergic systems, yet how these systems relate to whole-brain functional organisation is unclear. We asked whether functional connectivity weighted by mGluR5 and GABA-A receptor distributions (GLU- and GABA-enriched connectivity) differs in ASD, whether it is more variable across individuals, and whether the two measures are altered in the same brain regions. Using PET-informed receptor-enriched analysis of functional connectivity by targets (REACT) in 966 age-, sex- and motion-matched participants (483 autistic, 483 neurotypical) from ABIDE-I and ABIDE-II, we compared cortical networks with permutation inference and tested spatial correspondence against BrainSMASH nulls. Autistic participants showed small reductions in GLU-enriched connectivity in all seven cortical networks and in GABA-enriched connectivity in four (Cohen’s d −0.09 to −0.28), largest in the somatomotor network. GLU-enriched reductions held across all templates and parcellations tested; GABA-enriched reductions did not. Cortical variability was nominally higher in autism (p = 0.031) but did not survive correction for multiple comparisons. Diagnosis-related alterations in the two measures were strongly correlated across cortical (r = 0.75) and subcortical regions (r = 0.89), consistently across cohorts and sites, although the mean templates themselves correlated at r = 0.83. Exploratory cortico-subcortical models linked functional connectivity to intelligence quotient in neurotypical but not autistic participants. In summary, these findings suggest that ASD is associated with widespread reductions in receptor-weighted functional connectivity centred on sensorimotor cortex, with closely matching spatial patterns for both glutamatergic and GABAergic systems.

**Lay Summary:** Brain scans collected at rest can show how different brain regions work together. Some of these patterns follow where two chemical messengers, glutamate and GABA, act in the brain, based on separate scans of non-autistic adults. We combined resting brain scans from 966 autistic and non-autistic children, adolescents and adults with maps of where glutamate and GABA receptors are found in the brain. This let us ask how brain connectivity follows each chemical system. In autistic people, connectivity linked to both systems was weaker across wide areas of the brain, most clearly in regions that support movement and touch. The differences for glutamate and for GABA appeared in the same places, pointing to a shared pattern across the two systems. These findings connect brain-wide connectivity in autism to its chemical systems and give future studies a clearer starting point.

## 1. Introduction

Autism spectrum disorder (ASD) is a neurodevelopmental condition characterised by substantial heterogeneity in clinical presentation, cognitive abilities and neurobiology. Resting-state functional MRI (rs-fMRI) has revealed widespread functional connectivity (FC) alterations in autistic individuals, but the direction and spatial distribution vary across studies and individuals, with reports of both increased and decreased FC (Hahamy et al., 2015; Müller et al., 2011; Nunes et al., 2019; Benkarim et al., 2021; Ilioska et al., 2023). Recent work shows that individual FC deviations differ substantially yet converge at regional and network levels (Ilioska et al., 2026), such that group-average differences alone may not capture the organisation of the autistic brain (Mattoni et al., 2025; Roy and Uddin, 2021; Sigar et al., 2023).

Glutamatergic and GABAergic neurotransmission are central to the excitation–inhibition (E/I) framework proposed as one account of altered neural function in ASD (Rubenstein and Merzenich, 2003; Bourgeron, 2015; Lee et al., 2017; Sohal and Rubenstein, 2019), and magnetic resonance spectroscopy studies report glutamate- and GABA-related alterations that vary across brain regions and samples (Coghlan et al., 2012; Mendez et al., 2013; Ajram et al., 2017; Horder et al., 2018; Kolodny et al., 2020; Thomson et al., 2024). Receptor densities are distributed non-uniformly and are embedded in the brain’s functional organisation (Hansen et al., 2022). Receptor-enriched analysis of FC by targets (REACT) combines rs-fMRI with positron emission tomography (PET) receptor maps to estimate FC weighted towards specific receptor systems (Dipasquale et al., 2019) and has been applied to clinical samples (Martins et al., 2021), including autism-related local activity (Grumbach et al., 2025).

Two features of the literature motivate the present design. First, most studies treat the group mean as the quantity of interest, whereas heterogeneity-focused work suggests that autism may be better characterised by how individuals deviate from shared network-level patterns (Wolfers et al., 2019; Benkarim et al., 2021; Sigar et al., 2023). Second, molecular accounts such as the E/I framework are rarely tested against whole-brain functional MRI data in large samples, although recent work has begun to relate age-resolved ASD–TD connectivity differences to receptor maps (Li et al., 2026). Template-based approaches such as REACT offer an indirect but scalable test, although they remain template-weighted connectivity measures, not measurements of receptor availability.

It remains unclear whether ASD-related alterations in mGluR5- and GABA-A-weighted FC are expressed similarly across individuals and brain regions, so we considered inter-individual variability alongside group means. We focused on cortical functional brain networks (Yeo et al., 2011; Schaefer et al., 2018), including the somatomotor network (SMN), because atypical sensory and sensorimotor organisation is well documented in autism (Robertson and Baron-Cohen, 2017; Nunes et al., 2019; Roy and Uddin, 2021; Sigar et al., 2023). Because cortico-subcortical communication is reported to be atypical in ASD (Nair et al., 2013; Cerliani et al., 2015; Maximo and Kana, 2019), we also explored indirect statistical associations between template-weighted cortico-subcortical FC and full-scale IQ (FIQ) and, in ASD, Autism Diagnostic Observation Schedule (ADOS) total scores (Harlalka et al., 2019); these analyses are exploratory and hypothesis-generating.

Here, we used REACT in 966 age-, sex- and motion-matched autistic and neurotypical (NT) participants from ABIDE-I and ABIDE-II to ask: (i) is inter-individual variability in GLU- and GABA-enriched FC higher in ASD; (ii) which cortical networks show diagnosis-related differences; (iii) do the regional patterns of these differences correspond spatially, and how robust is that correspondence; and (iv) are cortico-subcortical indirect associations with intellectual functioning detectable? The SMN was examined in more detail post hoc because it showed the largest network-level effect, and the mediation analyses are exploratory. Together, these analyses test whether receptor-weighted connectivity in autism is altered in a shared, spatially organised way across glutamatergic and GABAergic systems, and where that pattern is most robust.

## 2. Methods

### 2.1 Participants, preprocessing and quality control

We used the Autism Brain Imaging Data Exchange (ABIDE-I and ABIDE-II; Di Martino et al., 2014, 2017). The initial study pool comprised 2,119 participants (1,013 ASD, 1,106 NT), of whom 1,565 (780 ASD, 785 NT) had processed data. Both releases were preprocessed with the same C-PAC pipeline (Craddock et al., 2013; version 1.8.7.dev1): slice-timing correction, motion realignment, nuisance regression (Friston 24 motion parameters, five aCompCor components from white-matter and cerebrospinal-fluid signals, mean cerebrospinal-fluid signal, second-order polynomials), band-pass filtering (0.01–0.1 Hz) and registration to MNI152NLin6Asym space at 3 mm. Global signal regression, despiking and volume-level motion censoring were not applied.

Mean Power framewise displacement (FD; Power et al., 2012) was taken from the C-PAC motion summaries. Participants with mean FD above 0.20 mm or missing FD were excluded; because the threshold applies to the scan-level mean, all volumes of retained participants were used. The quality-control cohort comprised 1,150 participants (528 ASD, 622 NT; 780 from ABIDE-I and 370 from ABIDE-II; Table 1; participant flowchart in Supplementary Figure S1). Data were publicly available and de-identified; ethical approval and consent were obtained by the contributing sites.

**Table 1.** Demographic characteristics of the quality-control cohort (n = 1,150).

| **Group** | **N** | **Male** | **Female** | **Age (Mean ± SD)** |
|---|---|---|---|---|
| ASD | 528 | 459 | 69 | 17.25 ± 8.73 |
| NT | 622 | 474 | 148 | 16.52 ± 7.85 |
| Total | 1150 | 933 | 217 | 16.86 ± 8.27 |

### 2.2 Receptor-enriched functional connectivity

Participant-specific glutamate- and GABA-enriched FC maps were generated with the Receptor-Enriched Analysis of Functional Connectivity by Targets (REACT) framework (Dipasquale et al., 2019; Figure 1), which uses PET receptor-density maps as spatial priors for resting-state fMRI. The primary templates were the mGluR5 map ([¹¹C]ABP688, n = 73; Smart et al., 2019) and the GABA-A benzodiazepine-site map ([¹¹C]flumazenil, n = 16; Nørgaard et al., 2021) from the Hansen et al. (2022) repository. The analysis mask was the MNI152 brain mask distributed with Nilearn (Abraham et al., 2014), resampled to the functional grid and used for both stages without grey-matter or receptor-density thresholding. The 1-mm templates were resampled to each participant’s 3-mm functional grid with third-order spline interpolation (image affine only). Because template intensity scales differed greatly, voxels with finite template values and non-zero BOLD variance were retained, and the template and BOLD time series were standardised to zero mean and unit variance (sample SD, ddof = 1).

**Figure 1.**
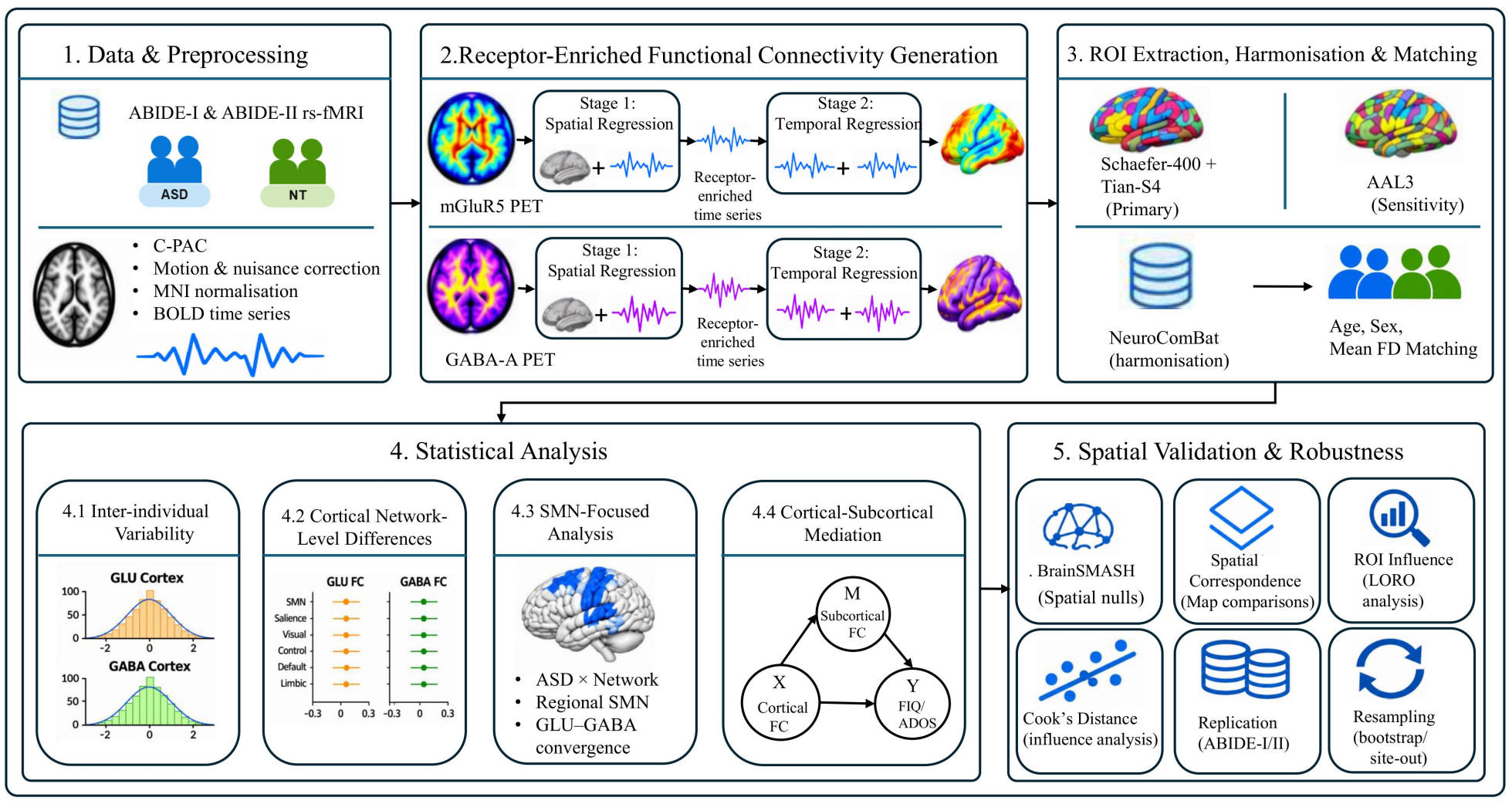
Workflow of the REACT-based glutamate- and GABA-enriched functional connectivity analysis: ABIDE participant selection and preprocessing, two-stage REACT with mGluR5 and GABA-A templates, regional feature extraction, and downstream analyses.

REACT was implemented as two sequential ordinary least-squares (OLS) regressions. In stage 1 (spatial regression), the standardised receptor-density vector X_z_ predicts the standardised voxelwise BOLD matrix Y_z_, estimating a receptor-enriched time series β_ts_:

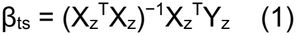

In stage 2 (temporal regression), the standardised time series β_ts,z_ predicts each voxel’s standardised BOLD signal, yielding the voxelwise receptor-enriched connectivity map β_fc_:

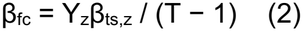

where T is the number of time points. Because both variables are standardised, β_fc_ equals the Pearson correlation between each voxel’s time series and the receptor-enriched time series. Participants would have been excluded if no valid voxels remained or the receptor-enriched time series had near-zero variance (SD < 10^−6^); none of the matched participants were. Each template was analysed in a separate single-template model with identical procedures. For sensitivity analyses we also averaged z-scored maps of three mGluR5 templates (Rosa-Neto, n.d., n = 22, as distributed with Hansen et al., 2022; DuBois et al., 2016, n = 28; Smart et al., 2019) and two GABA-A templates (Dukart et al., 2018, n = 6; Nørgaard et al., 2021); the mean GLU and GABA templates correlated at r = 0.825 (Supplementary Section 1.2). “GLU-” and “GABA-enriched” denote connectivity weighted by mGluR5 and GABA-A template distributions, not neurotransmitter concentration.

### 2.3 Regional features, harmonisation and matching

Mean FC was extracted from each region of a combined parcellation of 400 Schaefer cortical parcels (Schaefer et al., 2018) and 54 Tian-S4 subcortical parcels (Tian et al., 2020), giving 454 regions of interest. Cortical parcels were assigned to seven Yeo networks (Yeo et al., 2011): visual (VIS), somatomotor (SMN; SomMot in figures), dorsal attention (DAN), ventral attention (VAN), limbic (LIM), frontoparietal (FPN) and default mode (DMN). Tian parcels were grouped into seven bilateral structures (hippocampus, amygdala, thalamus, nucleus accumbens, pallidum, putamen, caudate) by averaging hemispheres. For sensitivity analyses, AAL3 regions (Rolls et al., 2020) were assigned to Yeo networks by maximum voxel overlap (Supplementary Sections 1.4 and 1.9).

Because ComBat requires tabular features, extraction preceded harmonisation. Site effects were removed with NeuroComBat (Fortin et al., 2018; Radua et al., 2020), with site as the batch variable and age (continuous), sex and diagnosis (categorical) as covariates to preserve. Non-finite values were treated as missing and imputed with the regional mean before harmonisation and the regional median after it; participants with missing site, age, sex or diagnosis, and sites with fewer than two participants, were excluded; values were winsorised at the 1st and 99th percentiles.

One-to-one matching without replacement on age, sex and mean FD was then used to limit confounding by variables known to influence FC (Power et al., 2012). Sex was matched exactly; age and FD were z-scored, Euclidean distances computed, a caliper of 0.36 applied and unique pairs chosen with the Hungarian algorithm to minimise total distance. Additional FIQ matching was used only for the mediation analyses (Section 2.4). The matched cohort comprised 966 participants (483 per group; 664 from ABIDE-I, 302 from ABIDE-II; 34 sites). Balance was evaluated with independent-samples t-tests (age, FD), a chi-square test (sex) and a Mann–Whitney U test (FD distributions). Groups were balanced for age (ASD 16.03 ± 6.72, NT 16.08 ± 6.83 years; p = 0.909), sex (427 males and 56 females per group) and mean FD (0.09 ± 0.04 mm; p = 0.190; Table 2), whereas FIQ was lower in ASD.

**Table 2.** Characteristics of the matched cohort (n = 966).

| **Variable** | **ASD (n = 483)** | **NT (n = 483)** | **p-value** | **SMD** |
|---|---|---|---|---|
| Age (years), mean ± SD | 16.03 ± 6.72 | 16.08 ± 6.83 | 0.9089 | −0.007 |
| Sex (male/female) | 427/56 | 427/56 | 1.0000 | — |
| Mean FD (mm), mean ± SD | 0.09 ± 0.04 | 0.09 ± 0.04 | 0.1896 | 0.084 |
| Median FD [IQR] | 0.0864 [0.0613, 0.1252] | 0.0824 [0.0571, 0.1179] | 0.1518 | — |
| FIQ, mean ± SD | 105.83 ± 17.28 | 112.65 ± 12.34 | <0.0001 | −0.455 |
| FIQ available, n (%) | 455 (94.20%) | 446 (92.34%) | — | — |
| Acquisition sites, n | 34 | 31 | — | — |
| ABIDE-I, n (%) | 328 (67.91%) | 336 (69.57%) | 0.5787 | — |
| ABIDE-II, n (%) | 155 (32.09%) | 147 (30.43%) | — | — |

### 2.4 Statistical analysis

Analyses used the harmonised features of the matched cohort (n = 966), with GLU- and GABA-enriched FC analysed separately. Tests were two-sided, and Benjamini–Hochberg (BH) false-discovery-rate (FDR) correction was applied within each family of tests, with q < 0.05 regarded as significant.

#### Variability

Regional values were first adjusted for confounds with an OLS model fitted across the matched cohort:

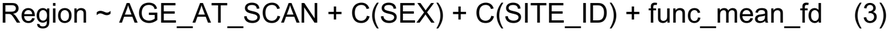

For each of the seven cortical networks and seven subcortical structures, the coefficient of variation (CV) was then computed separately in each group:

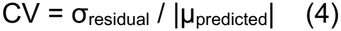

where σ_residual_ is the standard deviation of the residuals and |μ_predicted_| the absolute mean predicted value. Group differences were tested with two-sided Wilcoxon signed-rank tests on paired ASD and NT estimates across networks (cortical and subcortical separately for each system; four planned comparisons), reporting nominal p-values with Holm- and BH-adjusted values. Because CV is a ratio that becomes unstable as the mean approaches zero, differences are interpreted as relative variability (Pélabon et al., 2020).

#### Network-level group differences

For each Yeo network, the full and reduced (nuisance-only) models were

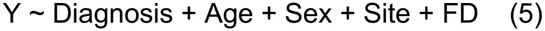

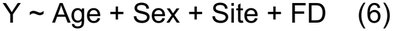

Cohen’s d quantified effect size. Inference used Freedman–Lane permutation (Freedman and Lane, 1983): residuals from the reduced model were permuted freely across participants (not restricted within site), added to the reduced-model fitted values and refitted with the full model (2,000 permutations; seed 42). The two-sided p-value was based on the absolute diagnosis coefficient with a plus-one correction:

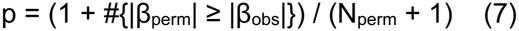

so that the minimum attainable p was 0.0005. Negative coefficients indicate lower connectivity in ASD. BH correction was applied across the seven networks within each system.

#### Somatomotor network analyses

Because the SMN showed the largest network-level effect, it was examined further; this selection is data-driven, so these analyses are descriptive. Diagnosis-by-network interactions were tested in a pooled participant-by-network model (966 × 7 = 6,762 observations; age and FD mean-centred) with participant-clustered standard errors:

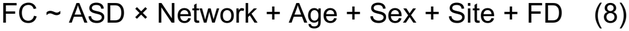

Six pairwise models contrasted the SMN with each other network in the same way; BH correction was applied across the six interaction terms and the six contrasts, separately for each system. Within the SMN, OLS models were fitted for each of the 77 Schaefer parcels (37 left- and 40 right-hemisphere):

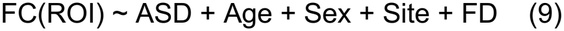

with BH correction across the 77 parcels per system. Directional consistency (the number of parcels with negative ASD coefficients) was assessed with exact binomial tests, interpreted descriptively because neighbouring parcels are spatially dependent. GLU–GABA similarity of parcel effects was quantified by Spearman correlation and tested against 5,000 BrainSMASH surrogate maps (Burt et al., 2020) generated from the GLU effect map, using Euclidean distances between parcel centroids (mean MNI coordinates), an exponential kernel, nine delta values (0.1–0.9), a variogram fitted to the lowest 25% of pairwise distances in 25 bins and seed 42. The two-sided spatial-null p-value was

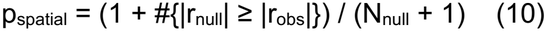

where r_obs_ is the observed and r_null_ the surrogate correlation.

#### Spatial correspondence

Regional group-mean, age-effect (OLS adjusted for diagnosis and sex) and diagnosis-effect (adjusted for age and sex) maps were constructed across the 400 cortical and 54 subcortical parcels. Pearson correlations between GLU- and GABA-enriched maps were tested against 5,000 BrainSMASH surrogates (Equation 10; separate cortical and subcortical distance matrices), giving six spatial-null tests. Robustness of the diagnosis-effect correspondence was examined with leave-one-ROI-out and Cook’s distance analyses (Cook, 1977; threshold 4/n), cohort-stratified analyses in ABIDE-I and ABIDE-II, a participant-level bootstrap (10,000 resamples) and leave-one-site-out validation across 34 sites (Supplementary Section 1.6).

#### Mediation

Exploratory regression-based models (Hayes, 2013; Preacher and Hayes, 2008; MacKinnon et al., 2002), following a cortical-to-thalamic design used for glutamate-enriched connectivity and cognition (Zheng et al., 2026) tested whether subcortical connectivity statistically mediated associations between cortical connectivity and cognition. Cortical network connectivity was the predictor (X), subcortical structure connectivity the mediator (M) and FIQ the outcome (Y), for four cortical-to-subcortical combinations (GLU→GLU, GLU→GABA, GABA→GLU, GABA→GABA; 7 × 7 = 49 pathways each, 196 in total). Models followed a three-equation framework:

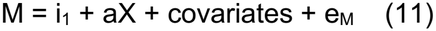

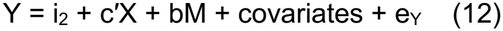

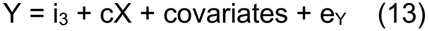

where path a is the association between cortical and subcortical connectivity, b that between subcortical connectivity and the outcome adjusted for cortical connectivity, c the total and c′ the direct association. The indirect effect was

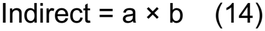

All models adjusted for age, sex and FD and used 10,000 non-parametric bootstrap resamples with percentile 95% confidence intervals (CIs). FIQ models were fitted separately in ASD and NT participants after additional nearest-neighbour matching on age, sex and FIQ (n = 442 per group; FIQ balanced after matching, p = 0.896); ADOS-total models used ASD participants with scores (n = 308; Supplementary Section 1.8). Pathways were nominally significant if paths a and b had p < 0.05 and the bootstrap CI excluded zero; no multiplicity correction was applied. Participants with missing values were excluded case-wise. Because the design is cross-sectional, indirect effects are statistical associations, not causal mediation.

#### Sensitivity analyses

Three sensitivity analyses used the same covariates, permutation scheme and FDR correction: (i) Schaefer-400 parcellation with mean GLU and GABA templates; (ii) AAL3 parcellation with the primary templates; and (iii) AAL3 parcellation with mean templates (Supplementary Sections 1.2–1.5).

## 3. Results

### 3.1 Inter-individual variability

Cortical CV was nominally higher in ASD than NT for both GLU-enriched (0.387 vs 0.361) and GABA-enriched FC (0.754 vs 0.697; both uncorrected p = 0.031; Figure 2). Neither difference survived correction across the four planned comparisons (Holm-adjusted p = 0.125; BH q = 0.063). Subcortical CV did not differ (GLU 0.731 vs 0.719; GABA 2.036 vs 2.046; uncorrected p ≥ 0.44).

**Figure 2.**
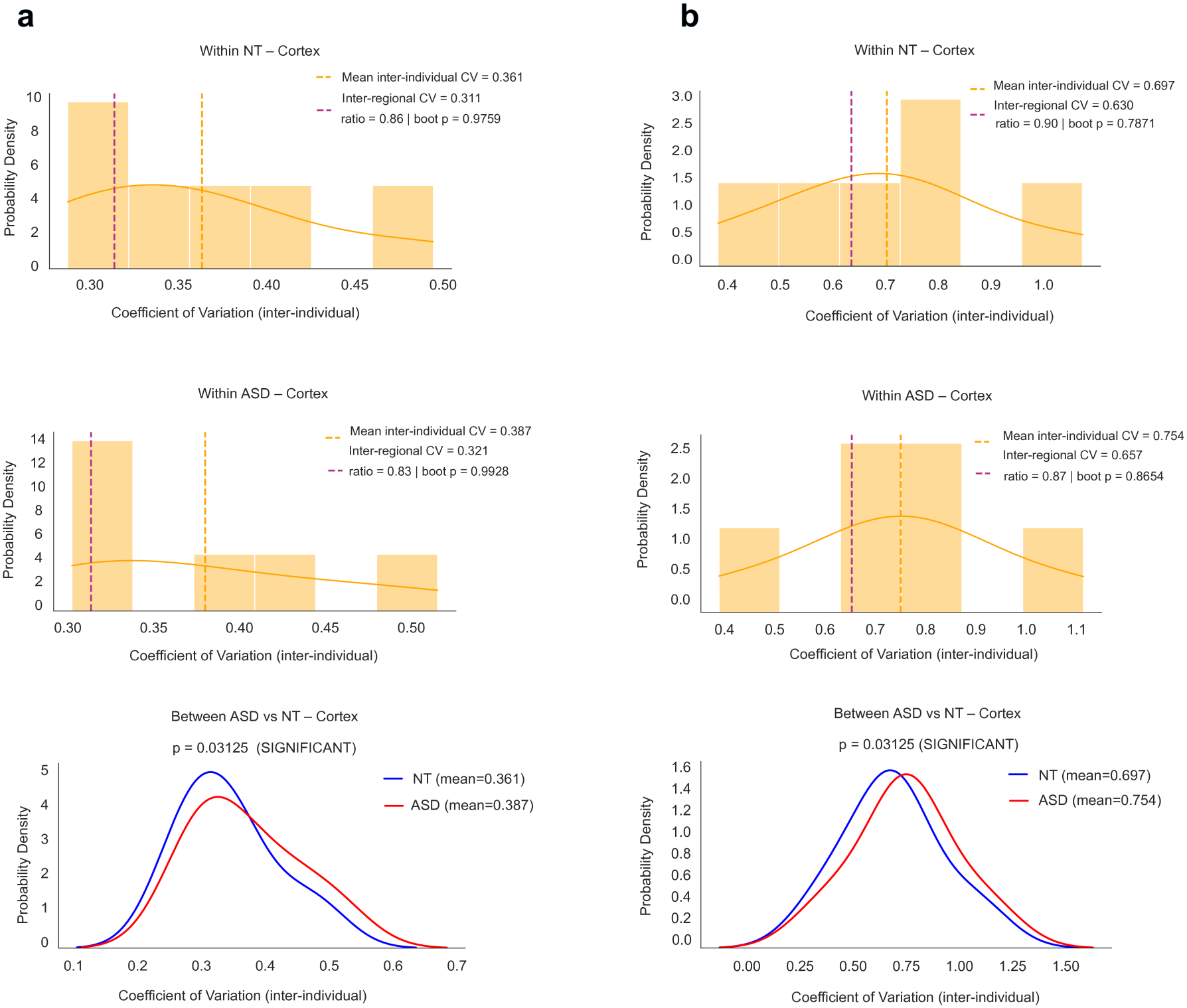
Inter-individual variability (coefficient of variation) in cortical GLU- and GABA-enriched connectivity in ASD and NT participants. Differences were nominal and did not survive correction.

### 3.2 Cortical network-level differences

GLU-enriched FC was significantly lower in ASD in all seven networks (all FDR q < 0.05; Figure 3a), with the largest effect in the SMN (d = −0.279, adjusted β = −0.0195, 95% CI [−0.0267, −0.0123], permutation p = 0.0005, q = 0.0007), followed by the salience/ventral attention (d = −0.213), visual (d = −0.206), limbic (d = −0.191), default (d = −0.189), dorsal attention (d = −0.131) and control (d = −0.088) networks. GABA-enriched FC was significantly lower in four networks (Figure 3b): SMN (d = −0.196, β = −0.0135, 95% CI [−0.0210, −0.0061], q = 0.0035), dorsal attention (d = −0.157), visual (d = −0.129) and salience/ventral attention (d = −0.120); limbic, control and default networks were not significant (q = 0.275). Because REACT models each template separately, with no established direct contrast (Dipasquale et al., 2019), the difference in the number of significant networks is descriptive.

**Figure 3.**
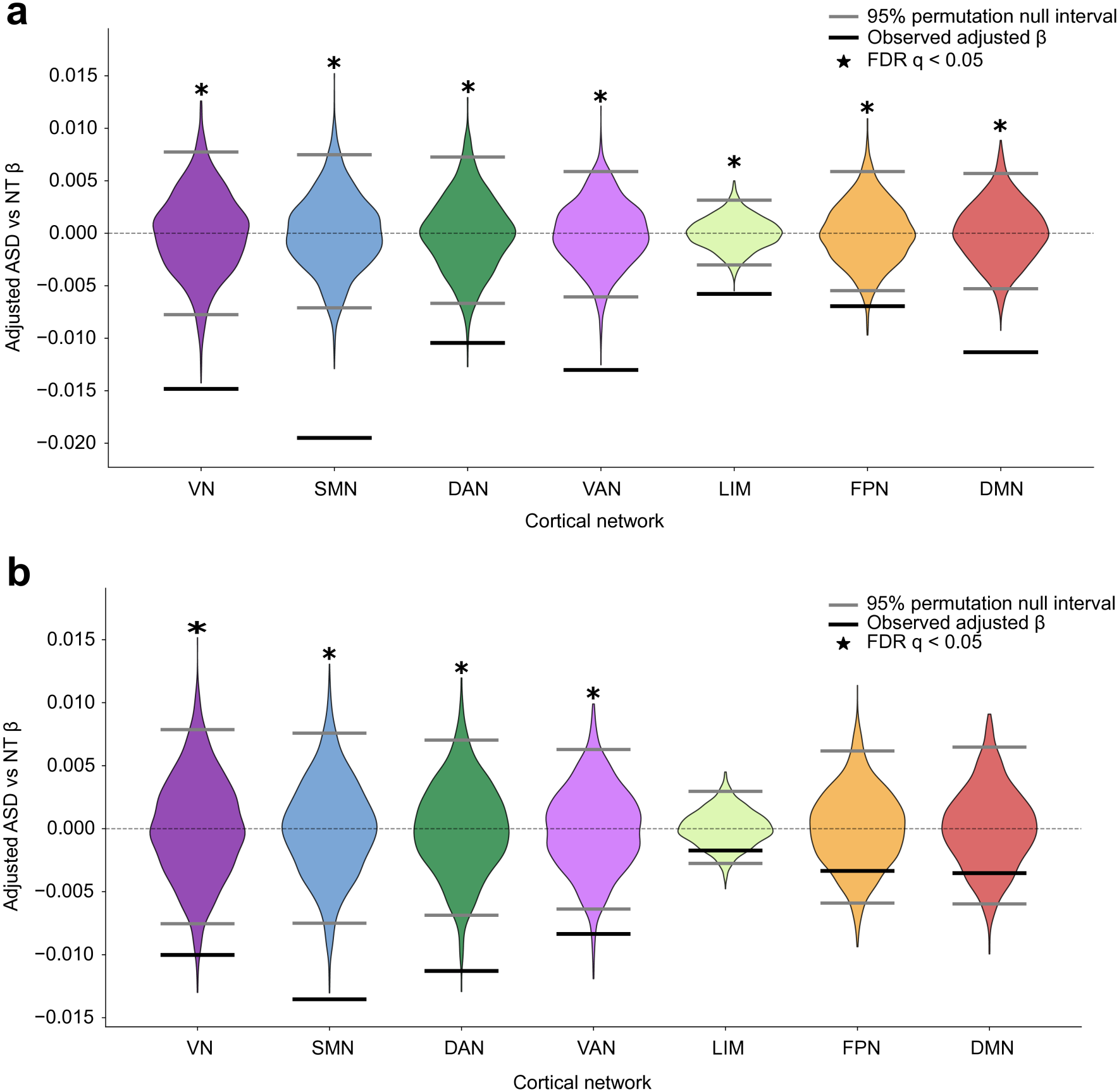
Cortical network-level ASD–NT differences in (a) GLU- and (b) GABA-enriched connectivity. Violins show permutation null distributions of adjusted β; black lines show observed β; asterisks denote FDR q < 0.05.

Diagnosis-by-network interactions did not survive FDR correction for either system (GLU SMN interaction p = 0.22; smallest GABA interaction p = 0.056), so the data do not establish SMN-selective effects. Pairwise contrasts nevertheless indicated larger SMN reductions than in five of six other networks for GLU and three of six for GABA (FDR q < 0.05).

For GLU-enriched FC, the SMN effect exceeded that in the dorsal attention, salience/ventral attention, limbic, control and default networks (all q ≤ 0.022) but not the visual network (q = 0.23). For GABA-enriched connectivity, it exceeded the limbic, control and default networks (all q = 0.006); the contrast with the salience/ventral attention network was nominal only (q = 0.053), and those with the visual and dorsal attention networks were not significant (q ≥ 0.38). These contrasts compare effect magnitudes and should be read alongside the absence of FDR-significant interactions.

### 3.3 Regional effects within the somatomotor network

Because it showed the largest effects, the SMN was examined post hoc at parcel level (77 parcels). All parcel effects were negative for both systems; 75 of 77 (97.4%) GLU-enriched and 53 of 77 (68.8%) GABA-enriched parcel effects were significant after FDR correction (Figure 4). The GLU and GABA parcel effects were strongly correlated (Spearman ρ = 0.759), which exceeded the BrainSMASH spatial null (empirical p = 0.0002, the minimum attainable with 5,000 surrogates). Because the SMN was selected in the same sample, these effects may be inflated and are descriptive.

**Figure 4.**
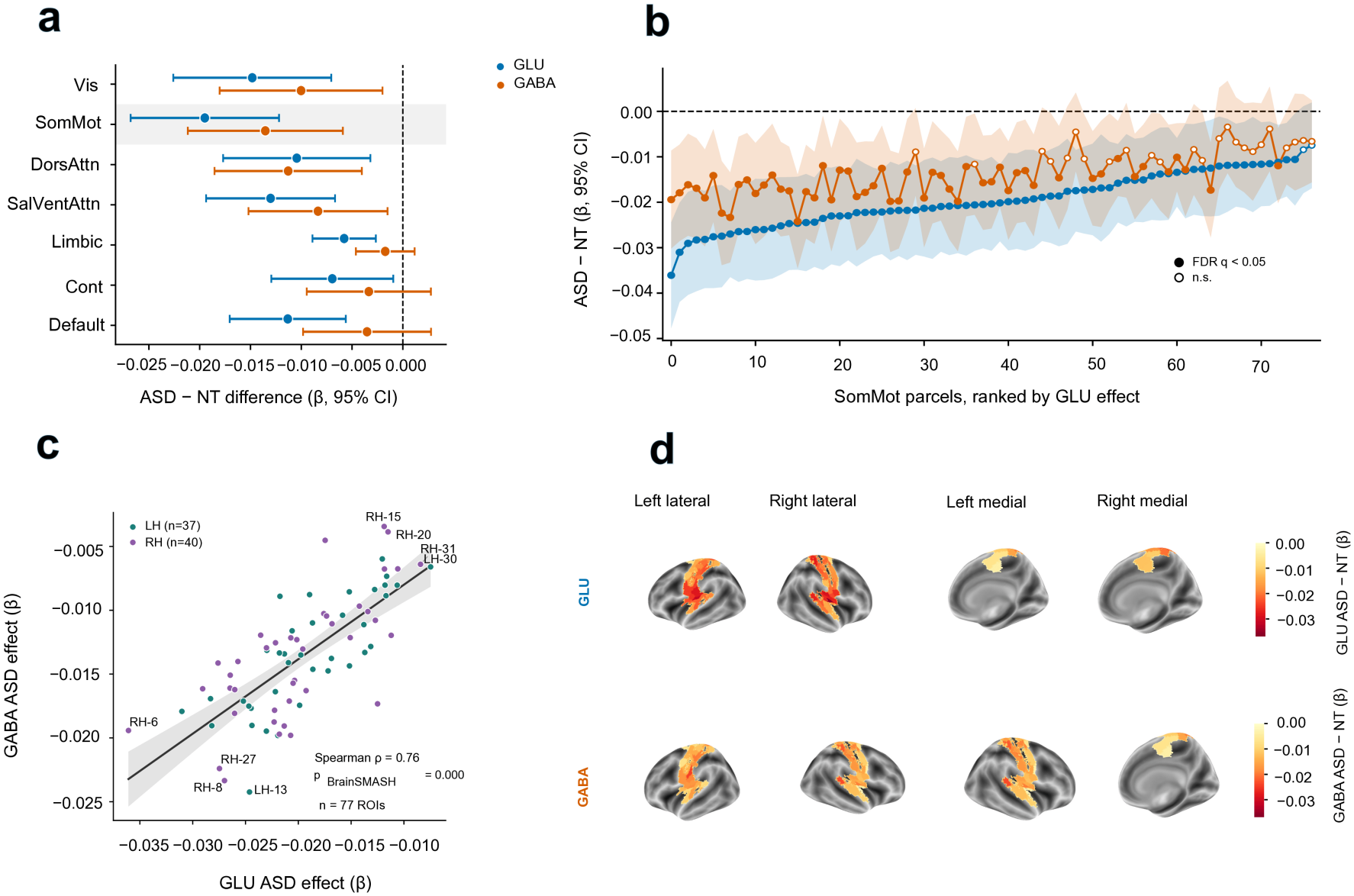
Somatomotor network (SMN) analysis. (a) Network-level effects; (b) parcel-level effects (77 parcels); (c) GLU–GABA parcel-effect correspondence with BrainSMASH result; (d) cortical surface maps.

The mean parcel coefficient was −0.0195 (range −0.0361 to −0.0075) for GLU-enriched and −0.0135 (range −0.0242 to −0.0034) for GABA-enriched FC. Significant GLU reductions were present in 36 of 37 left- and 39 of 40 right-hemisphere parcels, and significant GABA reductions in 24 of 37 and 29 of 40. Binomial sign tests supported directional consistency (all 77 effects negative for both systems) but are descriptive because neighbouring parcels are not independent.

### 3.4 Spatial correspondence between GLU- and GABA-enriched alterations

GLU and GABA maps were positively correlated across all six comparisons under BrainSMASH testing (Figure 5). For group-mean maps, r = 0.408 in the cortex (p_spatial = 0.048) and 0.661 in the subcortex (p_spatial ≤ 0.0002); for age-effect maps, r = 0.398 and 0.749; and for diagnosis-effect maps, r = 0.746 in the cortex and r = 0.887 in the subcortex (both p_spatial ≤ 0.0002).

**Figure 5.**
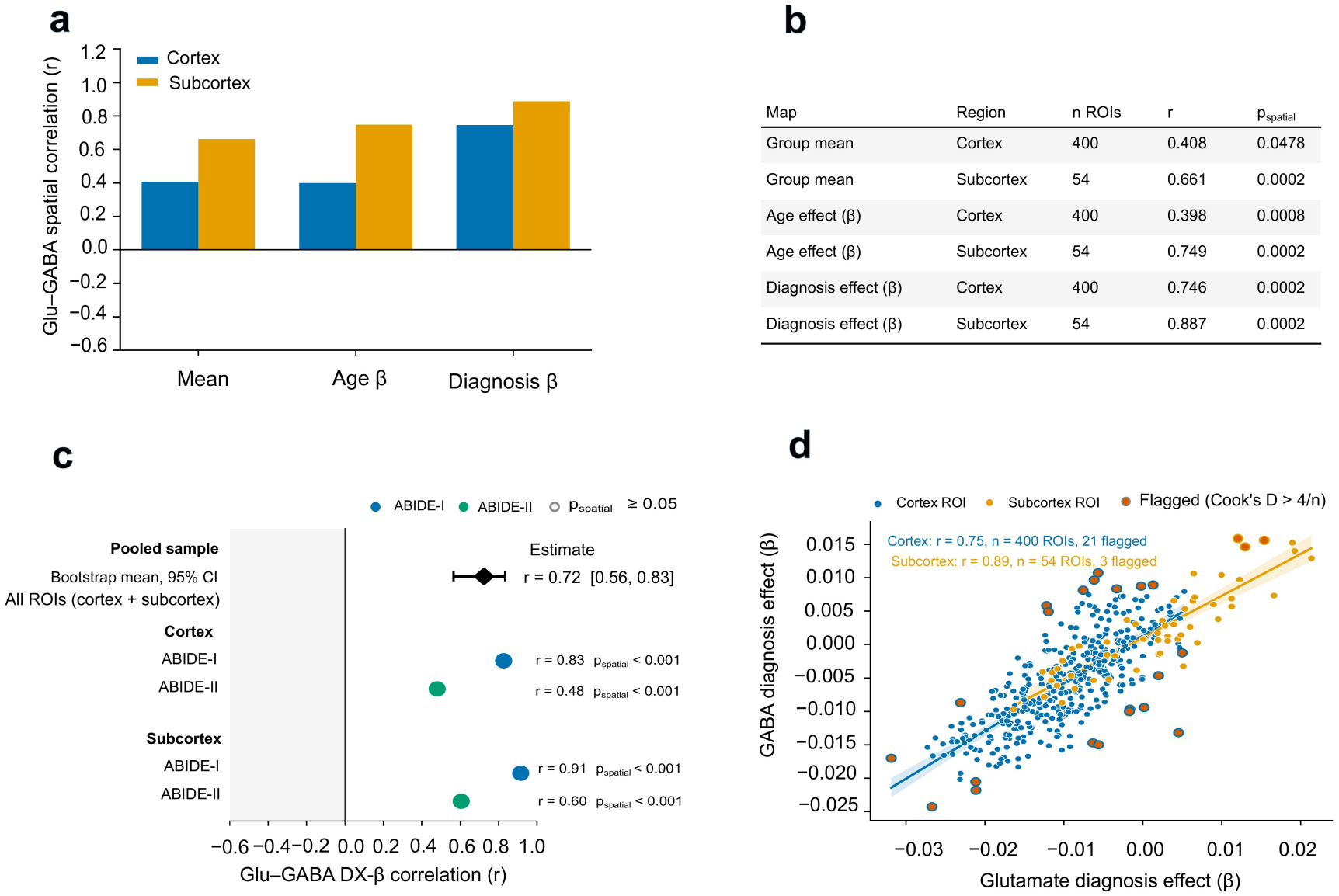
Robustness of GLU–GABA spatial correspondence (Schaefer-400, Tian-S4): (a, b) correlations and BrainSMASH results; (c) cohort-stratified and bootstrap analyses; (d) regional scatter plots with Cook’s distance-flagged regions.

The age-effect correspondence shows that the shared topography is not specific to the diagnostic contrast: GLU- and GABA-enriched maps were also correlated for group-mean and age-related effects. This is what would be expected if the two measures share spatial structure for reasons other than diagnosis, and it is a reason for caution in reading the diagnosis-effect correspondence as a coordinated neurotransmitter-specific alteration.

The diagnosis-effect correspondence was robust to analytic choices (Supplementary Section 1.6). Leave-one-ROI-out correlations ranged from 0.742 to 0.757 (cortex) and 0.879 to 0.900 (subcortex), despite 21 cortical and three subcortical regions exceeding the Cook’s distance threshold. Cohort-stratified correlations were positive in ABIDE-I (cortex r = 0.826; subcortex r = 0.915) and ABIDE-II (r = 0.480; r = 0.605). A participant-level bootstrap gave a pooled r = 0.724 (95% CI 0.565–0.833), and leave-one-site-out correlations ranged from 0.696 to 0.775 (cortex) and 0.856 to 0.902 (subcortex). Because the cohorts share the same pipeline, harmonisation and templates, this is not independent replication.

### 3.5 Sensitivity analyses

Using mean templates with the Schaefer atlas, GLU-enriched connectivity was lower across all seven networks and GABA-enriched FC was also lower across all seven (frontoparietal reduction marginal; q = 0.048). With AAL3 and primary templates, GLU-enriched reductions were significant in all seven networks, but GABA-enriched reductions only in the SMN and dorsal attention network; with AAL3 and mean templates they were significant in five networks. Thus, the number of networks with significant GABA-enriched reductions varied across pipelines (four in the primary analysis; seven, two and five in the others), whereas GLU-enriched reductions were significant in all seven networks in every pipeline, and the SMN showed the largest effect throughout (Supplementary Sections 1.3–1.5; Figures S4–S6).

Effect sizes were similar to the primary analysis: the SMN effect was d = −0.265 (GLU) and −0.238 (GABA) with Schaefer mean templates, −0.267 and −0.173 with AAL3 and primary templates (the dorsal attention network was the only other significant GABA effect, d = −0.148), and −0.255 and −0.231 with AAL3 and mean templates.

### 3.6 Exploratory mediation analyses

Among 196 cortical network–subcortical pathways per group, 44 met the nominal criteria for FIQ in NT participants (five GLU→GLU, 21 GLU→GABA, four GABA→GLU, 14 GABA→GABA), and none in ASD (Figure 6). The SMN contributed seven pathways across all four combinations, with the hippocampus recurring as mediator. Indirect effects varied in sign, several CI bounds were close to zero, no multiplicity correction was applied, and between-group contrasts were not tested, so these results are exploratory and not evidence of causal mediation. In ASD, ADOS-based analyses identified 29 nominal, uncorrected indirect associations, all involving the amygdala (17) or hippocampus (12) and none the SMN (Supplementary Section 1.8).

**Figure 6.**
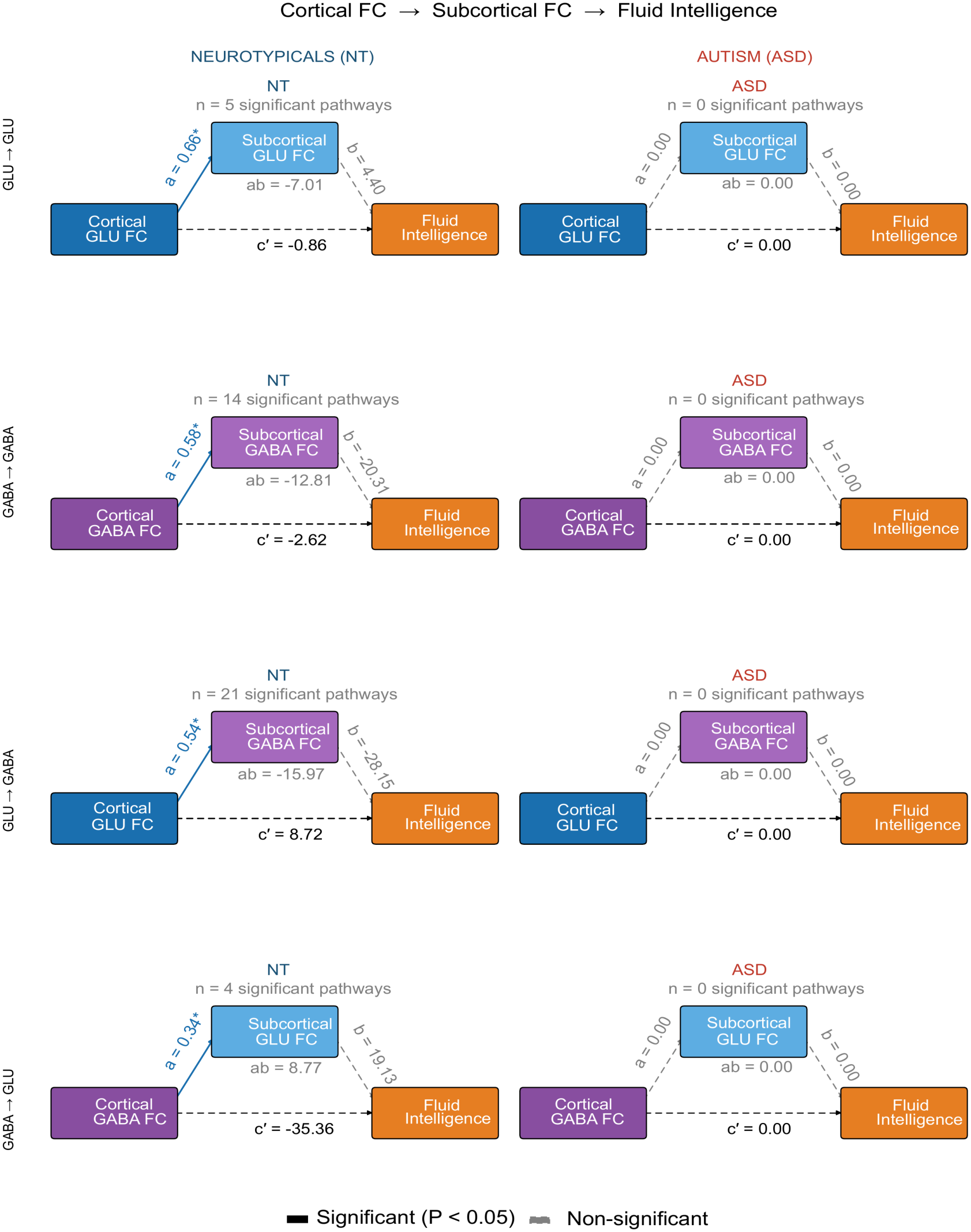
Exploratory mediation path diagrams for FIQ in NT and ASD participants (nominal, uncorrected).

In the GLU→GLU model, hippocampal GLU-enriched FC mediated the association between SMN GLU-enriched connectivity and FIQ (indirect effect a×b = 20.7, 95% bootstrap CI 8.4–33.7). In the GLU→GABA model, three SMN pathways were identified: a positive hippocampal indirect effect (a×b = 13.2, 95% CI 1.2–27.3) and negative thalamic (a×b = −5.8, 95% CI −12.1 to −0.9) and putaminal indirect effects (a×b = −6.1, 95% CI −12.5 to −0.9). Pathway-level results for the remaining combinations are given in Supplementary Section 1.7. For ADOS in ASD, all 29 nominal indirect effects were negative, and the salience/ventral attention network contributed the largest number of pathways.

## 4. Discussion

In 966 autistic and neurotypical participants, mGluR5-weighted FC was modestly lower in ASD across all seven cortical functional brain networks, GABA-A-weighted FC in four networks (and a varying number in sensitivity analyses), and the SMN showed the largest effects for both. Cortical inter-individual variability was nominally higher but did not survive correction, and the regional patterns of GLU- and GABA-enriched alterations corresponded closely in space.

The pattern is compatible with, but does not demonstrate, an E/I account of autism. Lower mGluR5- and GABA-A-weighted FC point in the same direction, which does not suggest a simple excess of excitation over inhibition; it is more consistent with a broad reduction in FC that follows the topography of both templates. Because both templates peak in cortical grey matter and are positively correlated, the present data cannot separate these possibilities.

These findings add a receptor-informed perspective to a literature reporting both increased and decreased FC across autistic populations, brain regions and developmental stages (Hahamy et al., 2015; Wolfers et al., 2019; Ilioska et al., 2023). Alterations appear distributed across systems rather than reflecting global hyper- or hypoconnectivity, and their reproducibility depends on analytic and sampling choices (King et al., 2019), although some features replicate across samples (Holiga et al., 2019) and atypical organisation varies across individuals (Hahamy et al., 2015; Nunes et al., 2019). Here, GLU-enriched FC was reduced across all functional brain networks, whereas significant GABA-enriched reductions varied across analytical approaches.

The nominally higher cortical CV is consistent with reports of idiosyncratic FC organisation in autism (Hahamy et al., 2015; Uddin, 2015; Benkarim et al., 2021; Ilioska et al., 2026), but the evidence is weak. With seven network pairs the smallest attainable Wilcoxon p was 0.016 (observed p = 0.031; higher CV in six of seven networks), four comparisons were planned, CV reflects relative rather than absolute dispersion, and harmonisation and winsorisation can alter dispersion. No individual-level variance test was performed, so the result is a hypothesis for future work and does not imply discrete subtypes.

The prominence of the SMN fits evidence for atypical sensory and motor processing in autism (Robertson and Baron-Cohen, 2017; Nunes et al., 2019) and for atypical cortico-subcortical sensory pathways (Maximo and Kana, 2019). Yet the SMN was identified post hoc, interaction tests did not establish SMN selectivity, and effects may be widespread; the finding is best read as a sensorimotor emphasis within a distributed pattern. This accords with a recent age-resolved analysis of ABIDE and ADHD-200 data, in which the most stable ASD–TD hypoconnectivity lay in sensorimotor and posterior sensory cortex and was spatially associated with mGluR5 (Li et al., 2026); given the overlapping data and different methods, we regard it as convergent, not replicating, evidence.

The small effects (|d| ≈ 0.09–0.28) are typical of large, heterogeneous samples such as ABIDE; their consistency across cohorts, atlases and templates is more informative than any single p-value. However, GABA-enriched effects depended on the pipeline (two to seven significant networks), so we regard the GLU-enriched reductions as the more stable result and the GABA-enriched reductions as supported mainly in the SMN. Li et al. (2026) similarly found GABA-A α5 associations in only one connectivity profile, with a sign that changed with age.

Spectroscopy measures regional metabolite concentrations in small voxels and has produced mixed findings in autism (Coghlan et al., 2012; Horder et al., 2018; Thomson et al., 2024), whereas REACT weights whole-brain connectivity by the distribution of a receptor in healthy adults and cannot index receptor availability or neurotransmitter release (Dipasquale et al., 2019). Adult templates applied to a childhood-to-adulthood sample add developmental uncertainty (Uddin et al., 2013).

The strong GLU–GABA spatial correspondence was robust across brain regions, cohorts, resampling and sites, but its interpretation is limited. Both measures derive from the same BOLD data, and the mean GLU and GABA templates correlated at r = 0.825, above the r ≈ 0.7 level suggested as a warning sign for insufficient template distinctiveness (Lawn and Mehta, 2026). We used single-template models, preferred when templates are collinear (Lawn et al., 2026), but did not test specificity against other receptor maps, random maps, a joint model or conventional FC, and BrainSMASH preserves spatial autocorrelation but not shared template structure. The correspondence therefore cannot be attributed to receptor-specific effects, although the differing numbers of significant networks suggest that the two measures are not identical.

The strong spatial correspondence does not contradict the different network-level distributions: network analyses quantify the magnitude and statistical evidence of ASD–NT differences within aggregated networks, whereas correspondence analyses assess whether the relative regional topography of effects is similar. Carey et al. (2022), using PET and MRS in a small adult sample, likewise reported altered mGluR5 availability in a striatal–thalamic region and an association between mGluR5 binding and GABA+ levels, although their methods and sample differ.

The mediation findings are exploratory. Indirect associations with FIQ in NT but not ASD participants do not establish a group difference without a formal comparison, 196 pathways were tested without correction, and FIQ differed between groups. We therefore make no claim about cognitive mechanisms.

Subcortical structures such as the thalamus, hippocampus and striatum are embedded in parallel cortico-subcortical circuits (Alexander et al., 1986) and altered thalamocortical connectivity has been reported in autism (Nair et al., 2013; Cerliani et al., 2015; Baran et al., 2023). Zheng et al. (2026) used a comparable cortical-to-thalamic mediation design for mGluR5-enriched connectivity and cognition in ageing; this is design precedent, not replication. The recurring role of the hippocampus in SMN-related pathways is therefore of interest, but pathways differed in sign, several CIs approached zero and no pathway-level correction was applied. The ADOS-based associations (amygdala, hippocampus) are likewise hypothesis-generating.

### Limitations

The templates are healthy-adult group maps of two receptor targets (mGluR5 and the GABA-A benzodiazepine site), not whole neurotransmitter systems or individual receptor profiles, and the GABA maps derive from small samples (n = 6 and 16). The templates were applied to a cohort spanning childhood to adulthood. Age-by-diagnosis effects were not tested. The SMN emphasis also appears in age effects on mGluR5-enriched FC (Zheng et al., 2026) and converges with sensorimotor hypoconnectivity in Li et al. (2026), so it may partly reflect the sensitivity of mGluR5-weighted measures rather than ASD specificity. Residual site effects remain possible, permutations were not restricted within site, global signal regression was not evaluated, and a standard brain mask rather than a grey-matter mask was used in stage 1. The design is cross-sectional and the cohort predominantly male (56 females per group). The ABIDE-I and ABIDE-II analyses are not independent replications, and overlap of participants between the two releases was not examined. Independent datasets, alternative preprocessing, specificity controls and individual-level variance tests are needed.

## 5. Conclusion

Autism was associated with widespread, small and non-identical reductions in mGluR5- and GABA-A-weighted FC, strongest in the somatomotor network, alongside nominally higher cortical variability and closely corresponding spatial patterns of GLU- and GABA-enriched alterations. Whether these patterns reflect distinct neurotransmitter-related contributions, rather than shared template structure, remains to be established.

## Data availability

The data used in this study are publicly available from the Autism Brain Imaging Data Exchange (ABIDE) initiative (ABIDE Preprocessed repository). PET-derived receptor-density templates were obtained from previously published studies and publicly available resources, as cited.

## Code availability

The custom code used for data processing, statistical analyses and figure generation is publicly available in GitHub repository (https://github.com/AbinayaVairam0903/asd-enriched-glu-gaba-study.git).

## Author contributions

Conceptualization, data curation, formal analysis, methodology, software, visualization and writing original draft (AV, JA); Visualization, review and editing (LU); Conceptualization, data curation, formal analysis, supervision, methodology, software, analysis, visualization, writing original draft, review and editing (DR)

## Acknowledgements

We acknowledge the generous support of IIT Jodhpur Core funds and the Computing facility. DR acknowledges the generous support of the NBRC Flagship program BT/MEDIII/NBRC/Flagship/Program/2019: Comparative mapping of common mental disorders (CMD) over the lifespan.

## Prior presentation / preprint

No preprint of this manuscript is available.

## Ethics statement

This study used publicly available, de-identified data from the Autism Brain Imaging Data Exchange (ABIDE-I and ABIDE-II). Data collection at each contributing site was approved by the local institutional review board, with informed consent obtained as reported by ABIDE.

## Supplementary Material

### 1.1 Participants and Dataset

The Autism Brain Imaging Data Exchange (ABIDE) provides multisite resting-state functional magnetic resonance imaging (rs-fMRI) data and associated phenotypic information for autism research (Di Martino et al., 2014, 2017). The present study included participants from both ABIDE-I and ABIDE-II. The initial study-specific cohort comprised 2,119 participants, including 1,013 individuals with autism spectrum disorder (ASD) and 1,106 neurotypicals (NT). The ASD group consisted of 539 participants from ABIDE-I and 474 from ABIDE-II, whereas the NT group consisted of 573 participants from ABIDE-I and 533 from ABIDE-II.

Participants without corresponding records in the processed functional connectivity (FC) datasets were excluded because the availability of processed imaging data was required for subsequent analyses. Following this exclusion, 1,565 participants were retained, comprising 780 individuals with ASD (403 from ABIDE-I and 377 from ABIDE-II) and 785 neurotypicals (468 from ABIDE-I and 317 from ABIDE-II).

To minimise the potential influence of head motion on FC estimates, additional quality control was performed using mean framewise displacement (FD). Participants with mean FD greater than 0.20 mm or missing mean FD values were excluded. Following this procedure, the quality-controlled cohort comprised 1,150 participants, including 528 individuals with ASD (351 from ABIDE-I and 177 from ABIDE-II) and 622 neurotypicals (429 from ABIDE-I and 193 from ABIDE-II).

Following quality control, the 1,150 eligible participants were subjected to one-to-one demographic and motion matching, as described in Section 2.1 of the main manuscript. This procedure yielded a final matched cohort of 966 participants (483 ASD and 483 NT), which was used for the primary analyses and the supplementary sensitivity analyses reported below. Matching was performed using exact matching on sex and distance-based matching on age and mean framewise displacement (FD), without replacement. The final matched cohort comprised 664 participants from ABIDE-I and 302 from ABIDE-II. Full-scale intelligence quotient (FIQ) was available for 455 ASD and 446 NT participants; after additional nearest-neighbour matching on age, sex and FIQ, 884 participants (442 ASD and 442 NT) were included in the FIQ mediation analyses. The participant selection, quality control and matching procedures are summarised in Figure S1.

Resting-state fMRI data were obtained from the ABIDE datasets preprocessed using the Configurable Pipeline for the Analysis of Connectomes (C-PAC; Craddock et al., 2013). The preprocessed four-dimensional blood-oxygen-level-dependent (BOLD) time series in standard Montreal Neurological Institute (MNI) space were used for subsequent voxel-wise and region-wise analyses.

**Figure S1.**
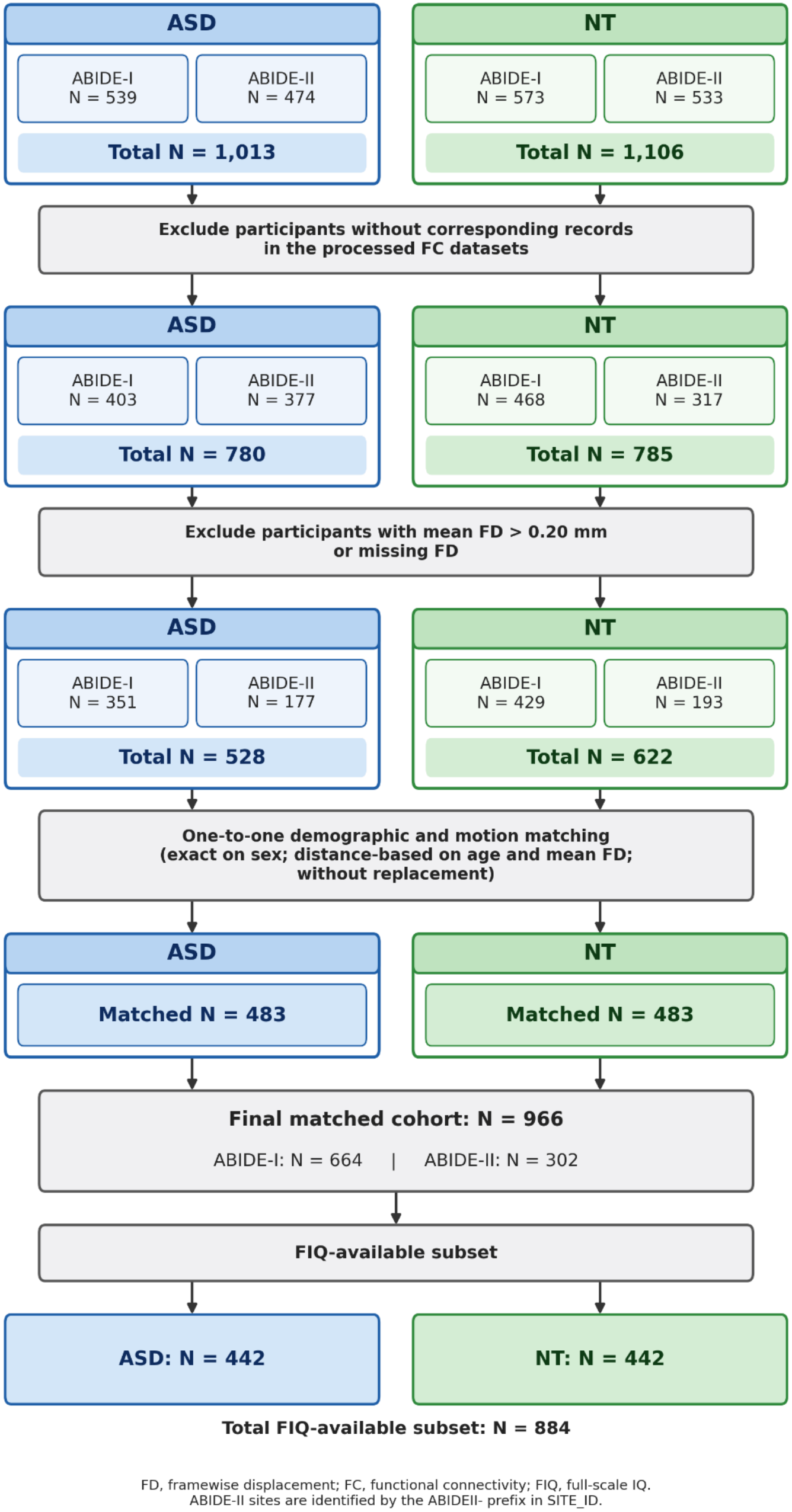
Participant selection, quality-control and matching flowchart for the ABIDE-I and ABIDE-II cohorts. The flowchart illustrates the initial ASD and Neurotypicals (NT) cohorts, exclusion of participants without corresponding records in the processed functional connectivity (FC) datasets, and subsequent exclusion of participants with mean framewise displacement (FD) greater than 0.20 mm or missing FD values. The quality-controlled cohort comprised 528 ASD participants and 622 neurotypicals. One-to-one demographic and motion matching was then performed using exact matching on sex and distance-based matching on age and mean FD, without replacement, yielding a final matched cohort of 966 participants (483 ASD and 483 neurotypicals). ABIDE-II sites are identified by the ‘ABIDEII-’ prefix in the SITE_ID variable. FD, framewise displacement; FC, functional connectivity.

### 1.2 Construction and validation of the mean GLU and GABA receptor maps

Receptor-enriched functional connectivity analyses relied on group-averaged (mean) normative maps of the glutamatergic and GABAergic systems. The GLU map was derived from three publicly available mGluR5 PET maps (ABP688) acquired in healthy adults (Rosa-Neto, n = 22; DuBois, n = 28; Smart, n = 73), and the GABA map from two publicly available GABA_A_ PET maps (flumazenil) acquired in healthy adults (Dukart, n = 6; Norgaard, n = 16). Within each modality, the maps were resampled, using continuous interpolation (nilearn resample_to_img), to the grid of the reference map (Rosa-Neto for GLU, 1 mm isotropic; Dukart for GABA, 3 mm isotropic, 61 × 73 × 61 voxels), z-scored across all finite voxels, and averaged voxelwise with equal weights to obtain the mean map (three maps for GLU, two for GABA). The Rosa-Neto, DuBois, Smart and Norgaard maps were provided at 1 mm isotropic resolution and the Dukart map at 3 mm; DuBois and Smart were therefore resampled onto the Rosa-Neto grid at the same voxel size, whereas Norgaard was downsampled from 1 mm to the 3 mm Dukart grid.

To validate the mean maps, we assessed the spatial agreement between the individual source maps and the correspondence between each source map and the mean map, using Pearson’s r across voxels within a common brain mask. The mask comprised voxels with valid data in all source maps (non-zero values for GLU; values above 1% of each map’s maximum for GABA), restricted to the MNI152 brain mask (with a 2 mm dilation margin for GLU; no dilation was applied for GABA, as 2 mm is smaller than its 3 mm voxel), yielding 2,030,558 voxels (1 mm grid; 2.03 L) for GLU and 51,457 voxels (3 mm grid; 1.39 L) for GABA. The two masks differ in voxel count for two reasons rather than because of different brain coverage. First, a GABA voxel has 27 times the volume of a GLU voxel; in volume, the masks differ by a factor of about 1.5.

Second, the inclusion criteria differ: the GLU criterion (non-zero data) retained essentially the whole MNI152 brain mask, whereas the GABA criterion (above 1% of the maximum in both maps) removes low-signal voxels such as sulcal and ventricular spaces, so that the GABA mask covered 73.7% of the MNI152 brain mask on the GABA grid. For display only, maps were z-scored within the brain mask, which does not affect the correlation coefficients.

Agreement between the individual source maps was high. For GLU, the pairwise source-map correlations were r = 0.932 (Rosa-Neto vs DuBois), r = 0.924 (DuBois vs Smart) and r = 0.866 (Rosa-Neto vs Smart). For GABA_A_, the two source maps (Dukart and Norgaard) correlated at r = 0.865. Because correlating a source map with a mean that contains it is inflated by construction (for two maps, the correlation with the mean is fully determined by the correlation between the maps), we also computed leave-one-out correlations, in which each source map was correlated with the mean of the remaining source maps. For GLU, the leave-one-out correlations were r = 0.904 (Rosa-Neto vs mean of DuBois and Smart), r = 0.957 (DuBois vs mean of Rosa-Neto and Smart) and r = 0.910 (Smart vs mean of Rosa-Neto and DuBois). For GABA_A_, with only two source maps, the leave-one-out correlation is identical to the pairwise correlation (r = 0.865). For completeness, the correlations of each source map with the full mean map, which includes that source map and are therefore higher than the leave-one-out values, were r = 0.948 (Rosa-Neto), 0.976 (DuBois) and 0.976 (Smart) for GLU, and r = 0.958 (Dukart) and 0.972 (Norgaard) for GABA_A_ (Figure S2b and S3b). The spatial distributions were visually concordant across source maps, with the highest values in cortical grey matter (Figure S2a and S3a). Together, the pairwise and leave-one-out correlations indicate that the mean maps capture the spatial pattern shared across independent source maps.

The mean GLU and mean GABA templates were correlated at r = 0.825, computed after resampling the GLU mean map to the GABA grid, across the 51,457 voxels of the GABA common mask (the GLU common mask was resampled with nearest-neighbour interpolation, and all 51,457 voxels lay within it), so that this comparison used one mask shared by both systems. This value exceeds the r ≈ 0.7 level that has been suggested as a warning sign for limited template distinctiveness in REACT (Lawn and Mehta, 2026), so the GLU- and GABA-enriched maps should not be assumed to index independent receptor systems.

Limitations. The GABA_A_ map is based on two source maps from small samples (Dukart, n = 6; Norgaard, n = 16; 22 participants in total, compared with 123 across the three GLU source maps), so the group-average estimate of receptor distribution is less precise than for GLU and may be more sensitive to individual variability or sample-specific noise. Both samples were healthy adults, and the mean maps describe normative group-level distributions, not individual receptor profiles. The two GABA_A_ source maps agreed well but not perfectly (r = 0.865), and the equal-weight average does not account for the difference in sample size. Results involving the GABA_A_ map should therefore be interpreted with this in mind.

**Figure S2.**
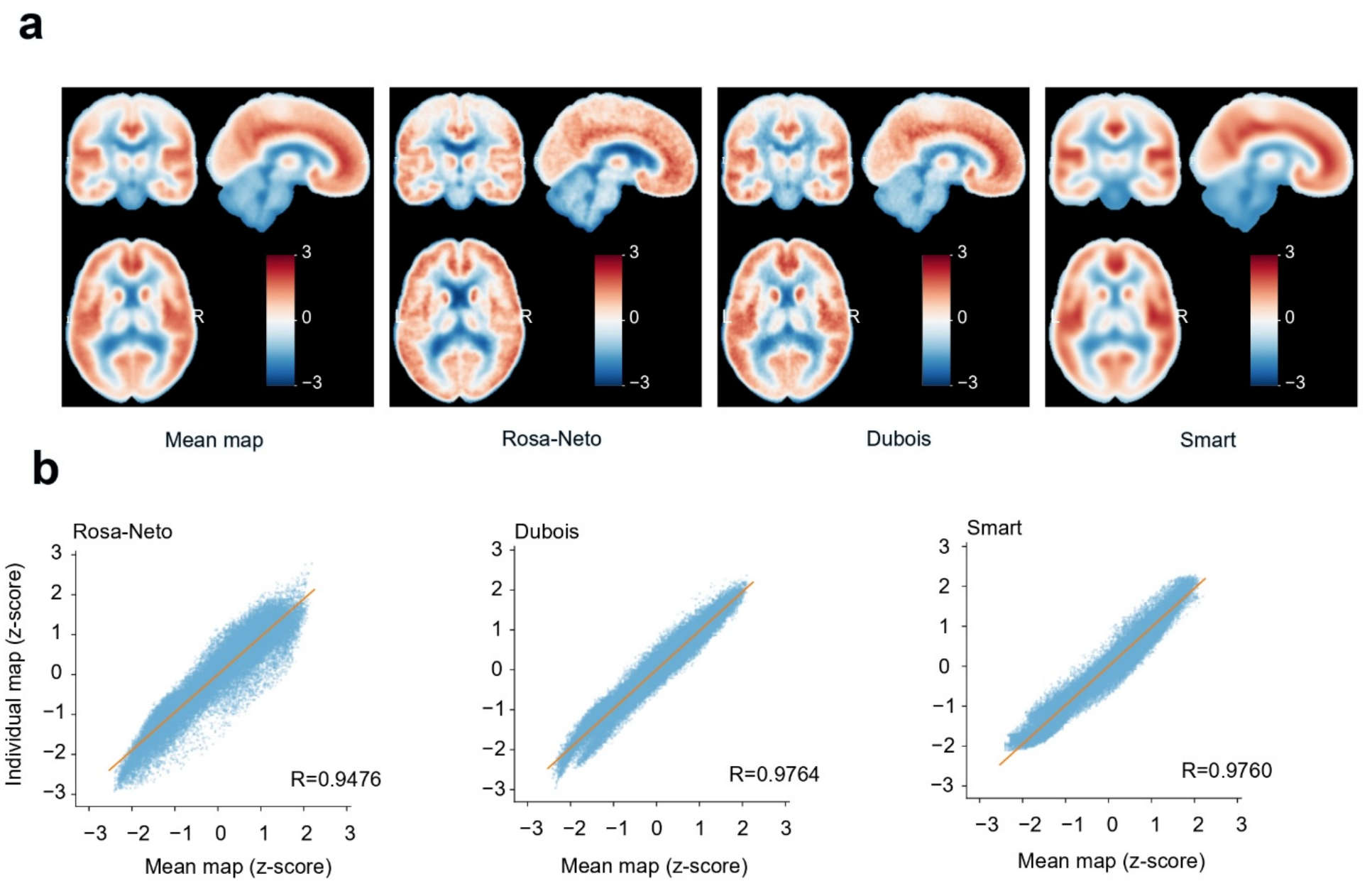
Construction of the mean GLU receptor map and spatial agreement among source maps. (a) Mean GLU (mGluR5) map and the individual source maps (Rosa-Neto, DuBois and Smart) as coronal, sagittal and axial slices at MNI coordinates x = 6, y = −18, z = 12 mm (z-scored within the brain mask for display; colour scale −3 to 3; L, left; R, right; P, posterior; A, anterior). (b) Voxelwise scatter plots of each source map against the mean map (z-scores). The orange line is the linear fit, and R is the Pearson correlation computed over all voxels within the common brain mask (2,030,558 voxels); for display, a random subset of up to 60,000 voxels is plotted.

**Figure S3.**
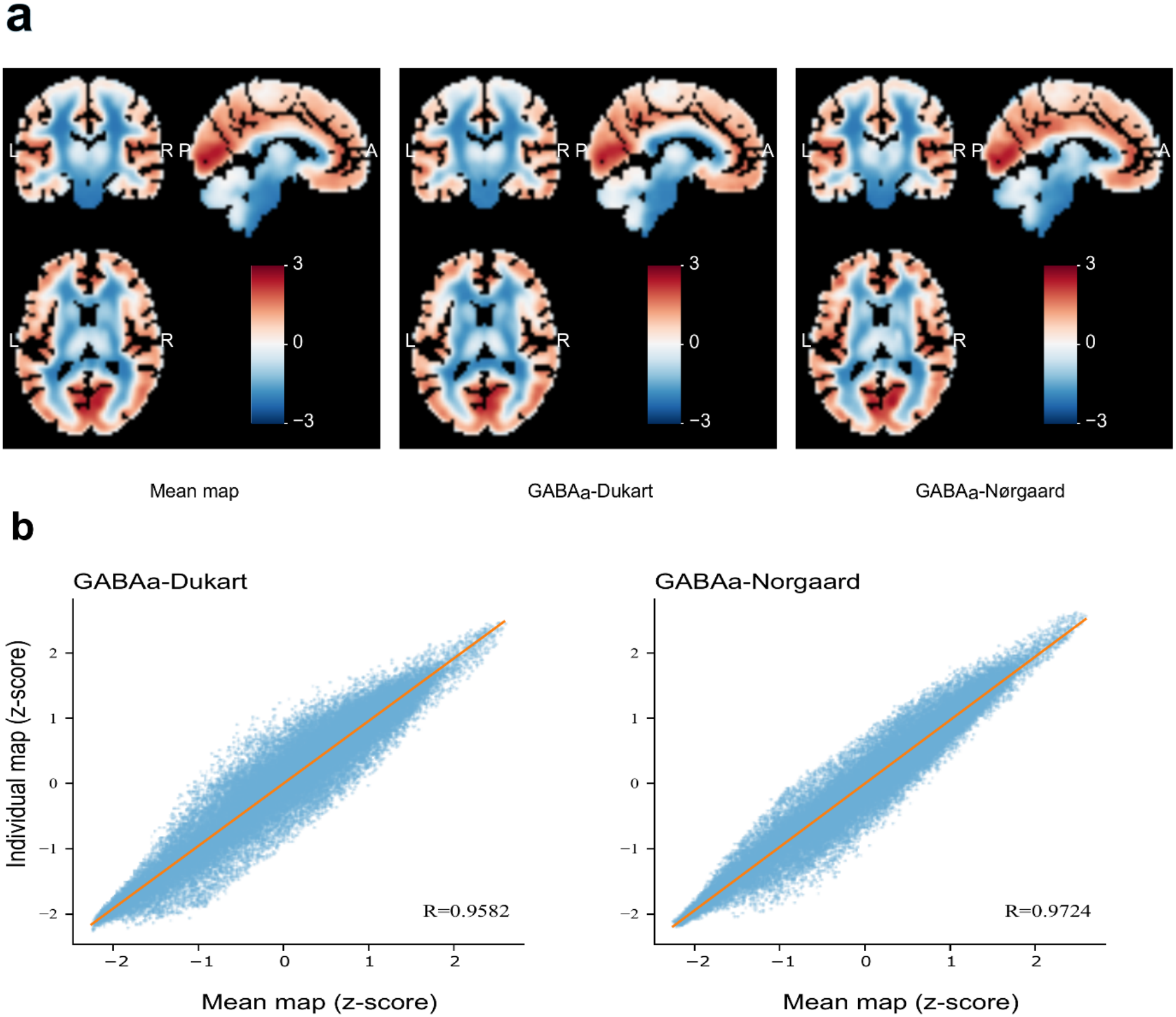
Construction of the mean GABA receptor map and spatial agreement among source maps. (a) Mean GABA_A_ map and the individual source maps (Dukart and Nørgaard) as coronal, sagittal and axial slices at MNI coordinates x = 6, y = −18, z = 12 mm (z-scored within the brain mask for display; colour scale −3 to 3; L, left; R, right; P, posterior; A, anterior). (b) Voxelwise scatter plots of each source map against the mean map (z-scores). The orange line is the linear fit, and R is the Pearson correlation computed over all voxels within the common brain mask (51,457 voxels).

### 1.3 Schaefer-400 Mean-Map Sensitivity Analysis

To assess the robustness of the primary network-level findings reported in Section 3.2 of the main manuscript to the use of alternative mean PET receptor-density templates, we repeated the analysis using the mean GLU and GABA maps across the seven Yeo-7 cortical networks. ASD and NT groups were compared using permutation-based inference (Freedman–Lane procedure) with 2,000 permutations. The minimum attainable permutation p-value was approximately 0.0005. Analyses included 966 participants (483 ASD and 483 NT), with site and mean framewise displacement (FD) included as covariates. Multiple comparisons across networks were controlled using the false discovery rate (FDR).

For GLU-enriched connectivity, ASD showed significantly lower connectivity than NT across all seven cortical networks (FDR q < 0.05; Figure S4a). The largest effect was observed in the somatomotor network (SMN; Cohen’s d = −0.265, adjusted β = −0.0188, 95% CI [−0.0261, −0.0116], permutation p = 0.0005, q = 0.0007). Significant reductions were also observed in the salience/ventral attention network (VAN; d = −0.217, β = −0.0136, 95% CI [−0.0199, −0.0073], q = 0.0007), visual network (VN; d = −0.205, β = −0.0147, 95% CI [−0.0224, −0.0070], q = 0.0007), default mode network (DMN; d = −0.175, β = −0.0106, 95% CI [−0.0164, −0.0049], q = 0.0007), limbic network (LIM; d = −0.174, β = −0.0054, 95% CI [−0.0085, −0.0024], q = 0.0007), dorsal attention network (DAN; d = −0.136, β = −0.0108, 95% CI [−0.0180, −0.0037], q = 0.0041), and frontoparietal control network (FPN; d = −0.085, β = −0.0069, 95% CI [−0.0128, −0.0009], q = 0.0185).

For GABA-enriched connectivity, ASD also showed significantly lower connectivity than NT across all seven cortical networks, although the reduction in the frontoparietal control network (FPN) was marginal (Figure S4b). As observed for GLU, the largest effect was found in the SMN (Cohen’s d = −0.238, adjusted β = −0.0175, 95% CI [−0.0251, −0.0099], permutation p = 0.0005, q = 0.0035). Significant reductions were also observed in the dorsal attention network (DAN; d = −0.184, β = −0.0139, 95% CI [−0.0212, −0.0067], q = 0.0035), salience/ventral attention network (VAN; d = −0.178, β = −0.0122, 95% CI [−0.0190, −0.0055], q = 0.0035), visual network (VN; d = −0.177, β = −0.0126, 95% CI [−0.0201, −0.0052], q = 0.0035), limbic network (LIM; d = −0.150, β = −0.0047, 95% CI [−0.0077, −0.0016], q = 0.0035), default mode network (DMN; d = −0.120, β = −0.0084, 95% CI [−0.0146, −0.0021], q = 0.0111), and frontoparietal control network (FPN; d = −0.072, β = −0.0063, 95% CI [−0.0126, 0.0000], q = 0.0480).

Together, these analyses show a consistent pattern of GLU- and GABA-enriched connectivity reductions across the seven cortical networks, with the largest effects observed in the somatomotor network (SMN). The Schaefer-400 mean-map sensitivity analysis reproduces the overall pattern of the primary network-level findings, supporting their robustness to alternative PET receptor-density templates.

**Figure S4.**
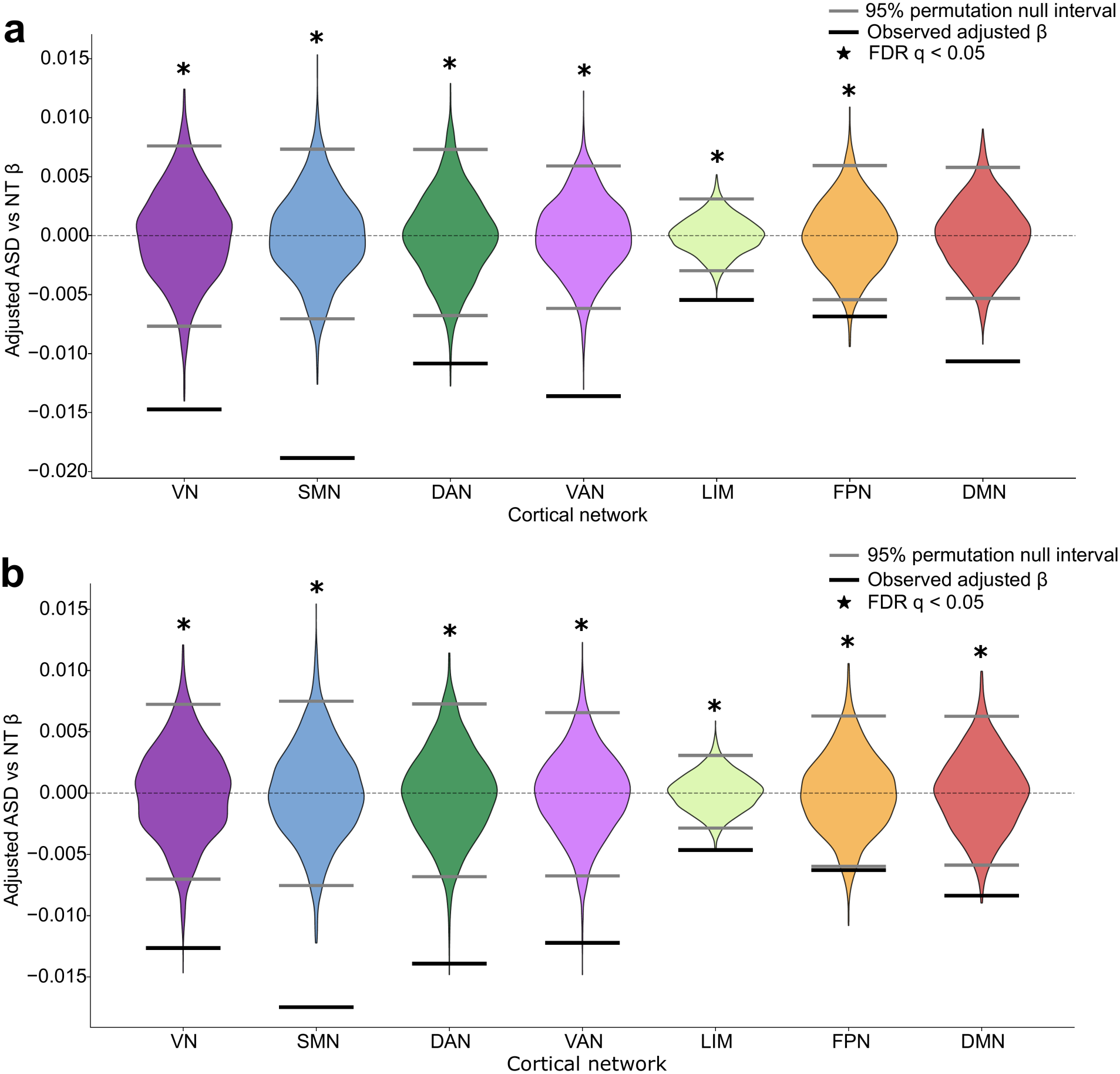
Cortical network-level differences in GLU- and GABA-enriched connectivity between ASD and neurotypicals with mean map and Schaefer parcellations. The two-panel figure illustrates diagnosis-related differences in receptor-enriched functional connectivity across the seven Yeo-7 cortical networks. (a) GLU-enriched connectivity and (b) GABA-enriched connectivity. Violin shapes show the permutation null distribution of ASD-versus-NT adjusted β coefficients; gray horizontal lines indicate the 95% permutation null interval, and black horizontal lines indicate the observed covariate-adjusted ASD-versus-NT regression coefficient (β). Asterisks denote statistically significant group differences after false discovery rate (FDR) correction (q < 0.05). Negative β values indicate lower receptor-enriched connectivity in ASD compared with neurotypicals. Both GLU- and GABA-enriched connectivity showed significant reductions across all seven cortical networks (VN, SMN, DAN, VAN, LIM, FPN, DMN), although the GABA-enriched connectivity reduction in the FPN was marginal.

### 1.4 AAL3 Atlas-Based Analysis Using the Primary PET Templates

To further assess the robustness of receptor-enriched connectivity differences using an alternative parcellation and the primary PET templates, we repeated the network-level analysis using the AAL3 atlas, aggregating regions into the seven Yeo-7 cortical networks. ASD and NT groups were compared using permutation-based inference (Freedman–Lane procedure) with 2,000 permutations, adjusting for site and mean framewise displacement (FD). Multiple comparisons across networks were controlled using the false discovery rate (FDR).

To summarise AAL3-based REACT values at the Yeo-7 network level, the Yeo-7 atlas was resampled to the AAL3 atlas grid using nearest-neighbour interpolation. Each non-background AAL3 region was assigned to the Yeo network with the greatest voxel overlap within that region, after excluding background voxels from the Yeo atlas. Thus, each AAL3 region was assigned to a single dominant Yeo-7 network. For each participant, the network-level REACT value was calculated as the unweighted mean of the AAL3 ROI values assigned to that network.

For GLU-enriched connectivity, ASD showed significantly lower connectivity than NT across all seven cortical networks (FDR q < 0.05; Figure S5a). The largest effect was observed in the somatomotor network (SMN; Cohen’s d = −0.267, adjusted β = −0.0151, 95% CI [−0.0211, −0.0090], permutation p = 0.0005, q = 0.0021). Significant reductions were also observed in the limbic network (LIM; d = −0.190, β = −0.0067, 95% CI [−0.0104, −0.0029], q = 0.0021), default mode network (DMN; d = −0.153, β = −0.0081, 95% CI [−0.0131, −0.0030], q = 0.0021), salience/ventral attention network (VAN; d = −0.162, β = −0.0097, 95% CI [−0.0153, −0.0040], q = 0.0021), frontoparietal control network (FPN; d = −0.146, β = −0.0080, 95% CI [−0.0129, −0.0032], q = 0.0021), visual network (VN; d = −0.151, β = −0.0084, 95% CI [−0.0144, −0.0025], q = 0.0064), and dorsal attention network (DAN; d = −0.121, β = −0.0094, 95% CI [−0.0168, −0.0020], q = 0.0140). As with the Schaefer-based analysis, GLU-enriched connectivity reductions were widespread and significant across the entire cortex, with the strongest effect in the SMN, confirming the robustness of this finding across parcellation schemes.

For GABA-enriched connectivity using the AAL3 atlas, significant reductions survived FDR correction in only two of the seven cortical networks (Figure S5b): the somatomotor network (SMN; d = −0.173, β = −0.0097, 95% CI [−0.0159, −0.0035], permutation p = 0.0040, q = 0.0280) and the dorsal attention network (DAN; d = −0.148, β = −0.0102, 95% CI [−0.0176, −0.0028], p = 0.0095, q = 0.0332). No significant group differences were detected in the frontoparietal control (d = −0.069, q = 0.2076), salience/ventral attention (d = −0.051, q = 0.2851), visual (d = −0.049, q = 0.3057), limbic (d = −0.040, q = 0.3498), or default mode network (d = 0.023, q = 0.8231) after FDR correction.

Across the AAL3-based analysis, GLU-enriched connectivity reductions remained significant across all seven cortical networks, whereas GABA-enriched reductions were restricted to the SMN and DAN. The SMN showed the largest observed standardized effect for both receptor systems. These results indicate that the extent of GABA-enriched connectivity alterations is more sensitive to parcellation choice than the GLU-enriched findings.

**Figure S5.**
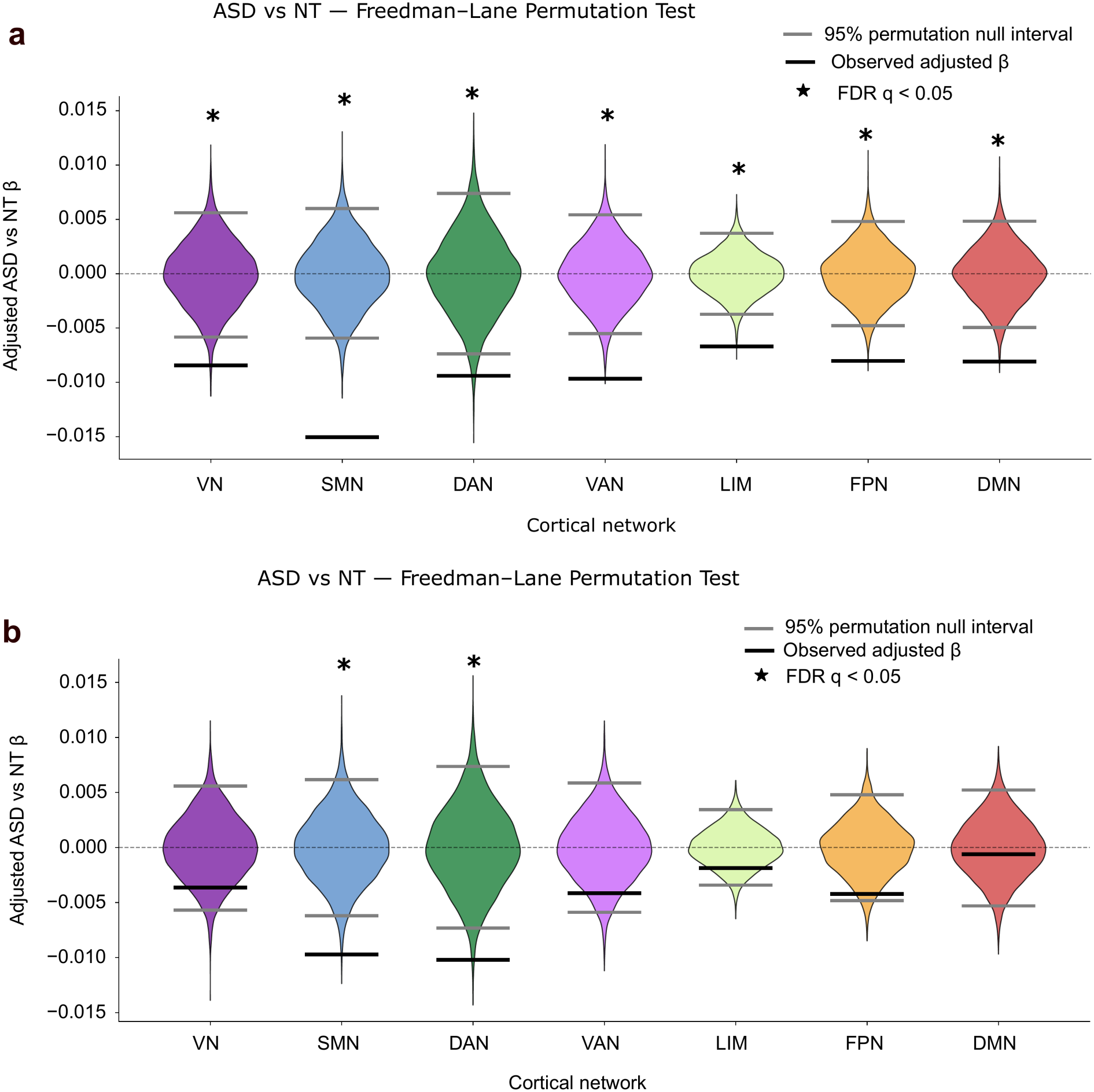
Cortical network-level differences in GLU- and GABA-enriched connectivity between ASD and neurotypicals with primary PET map and AAL3 parcellations. (a) GLU-enriched and (b) GABA-enriched connectivity, shown for the seven Yeo-7 cortical networks. Violin shapes show the permutation null distribution of ASD-versus-NT adjusted β coefficients; gray horizontal lines indicate the 95% permutation null interval, and black horizontal lines indicate the observed covariate-adjusted ASD-versus-NT regression coefficient (β). Asterisks denote statistically significant group differences after FDR correction (q < 0.05).

### 1.5 AAL3 Atlas-Based Analysis Using Mean PET Templates

As a further check on the robustness of the receptor-enriched connectivity findings, we repeated the network-level analysis using mean PET templates (rather than the primary PET templates) for GLU and GABA, parcellated with the AAL3 atlas and aggregated into the seven Yeo-7 cortical networks. ASD and NT groups were compared using permutation-based inference (Freedman–Lane procedure) with 2,000 permutations, adjusting for site and mean framewise displacement (FD). The minimum attainable permutation p-value was approximately 0.0005. Multiple comparisons across networks were controlled using the false discovery rate (FDR).

For GLU-enriched connectivity, ASD showed significantly lower connectivity than NT across all seven cortical networks (FDR q < 0.05; Figure S6a). The largest effect was observed in the somatomotor network (SMN; Cohen’s d = −0.255, adjusted β = −0.0147, 95% CI [−0.0208, −0.0086], permutation p = 0.0005, q = 0.0035). Significant reductions were also observed in the salience/ventral attention network (VAN; d = −0.164, β = −0.0100, 95% CI [−0.0157, −0.0042], q = 0.0035), limbic network (LIM; d = −0.170, β = −0.0062, 95% CI [−0.0100, −0.0025], q = 0.0042), default mode network (DMN; d = −0.140, β = −0.0076, 95% CI [−0.0126, −0.0025], q = 0.0042), frontoparietal control network (FPN; d = −0.141, β = −0.0079, 95% CI [−0.0127, −0.0030], q = 0.0035), visual network (VN; d = −0.146, β = −0.0083, 95% CI [−0.0142, −0.0023], q = 0.0070), and dorsal attention network (DAN; d = −0.136, β = −0.0104, 95% CI [−0.0178, −0.0030], q = 0.0070). GLU-enriched connectivity reductions were therefore widespread and significant across the entire cortex, with the strongest effect again in the SMN, consistent with both the Schaefer-based mean-map analysis (Section 1.3) and the AAL3 analysis using the primary PET templates (Section 1.4).

For GABA-enriched connectivity, ASD showed significantly lower connectivity than NT in five of the seven cortical networks (Figure S6b): the somatomotor network (SMN; d = −0.231, β = −0.0136, 95% CI [−0.0199, −0.0072], permutation p = 0.0005, q = 0.0035), dorsal attention network (DAN; d = −0.185, β = −0.0133, 95% CI [−0.0208, −0.0059], p = 0.0010, q = 0.0035), frontoparietal control network (FPN; d = −0.120, β = −0.0070, 95% CI [−0.0121, −0.0020], p = 0.0070, q = 0.0122), limbic network (LIM; d = −0.139, β = −0.0051, 95% CI [−0.0088, −0.0015], p = 0.0070, q = 0.0122), and salience/ventral attention network (VAN; d = −0.115, β = −0.0078, 95% CI [−0.0139, −0.0017], p = 0.0095, q = 0.0133). The visual network (VN; d = −0.088, β = −0.0055, 95% CI [−0.0110, 0.0000], p = 0.0495, q = 0.0577) and default mode network (DMN; d = −0.073, β = −0.0050, 95% CI [−0.0105, 0.0004], p = 0.0695, q = 0.0695) showed nonsignificant trends toward lower GABA-enriched connectivity in ASD but did not survive FDR correction.

Using the AAL3 atlas with mean PET templates, GLU-enriched connectivity reductions remained significant across all seven cortical networks, whereas GABA-enriched reductions were observed in five networks. Compared with the AAL3 analysis using the primary PET templates (Section 1.4), the mean-map approach identified a broader distribution of significant GABA-enriched connectivity reductions. The SMN showed the largest observed standardized effect for both receptor systems. Together, these findings indicate that GLU-enriched connectivity reductions were relatively consistent across the tested analytical configurations, whereas the spatial extent of GABA-enriched reductions was more dependent on PET-template selection.

**Figure S6.**
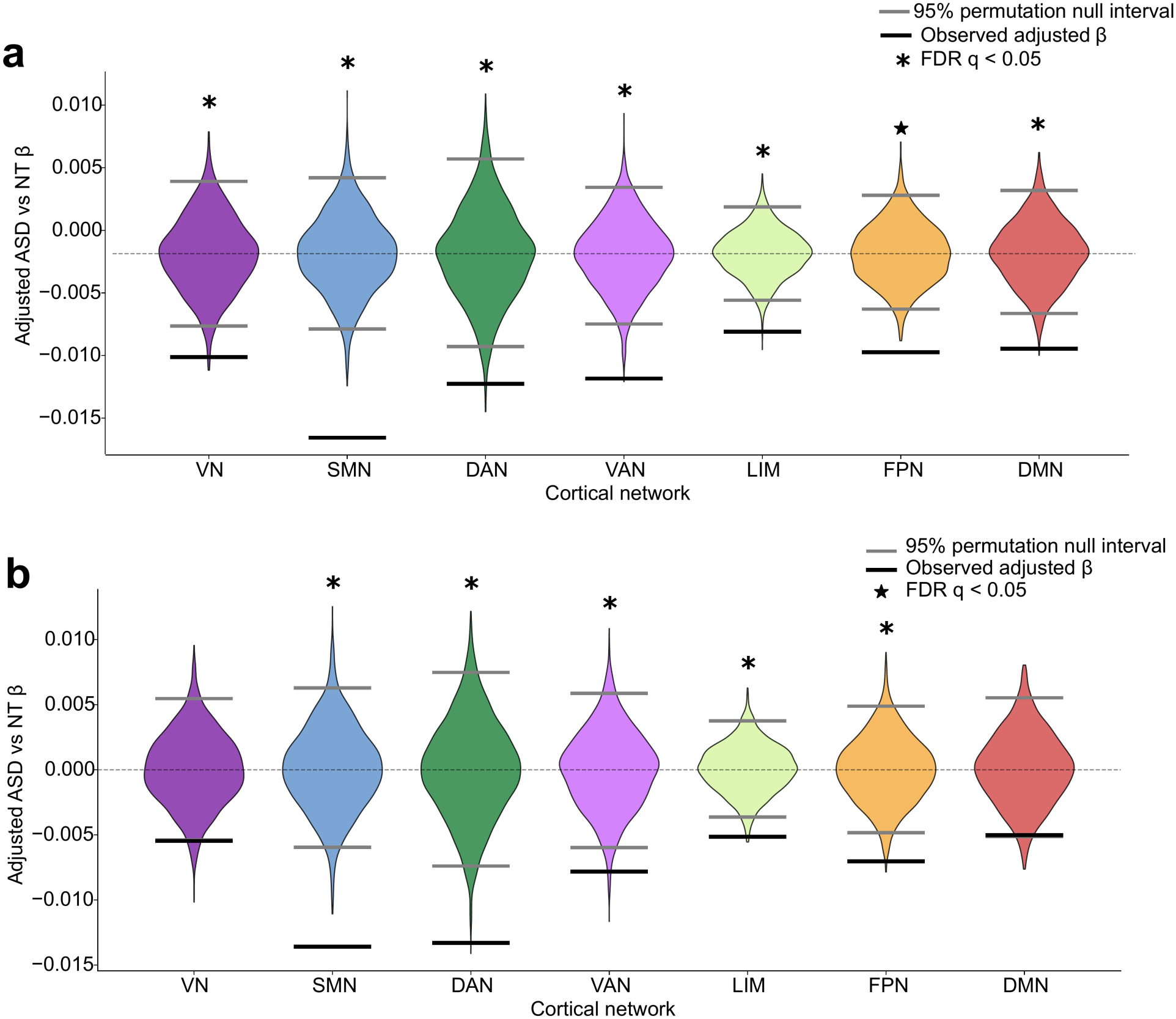
Cortical network-level differences in GLU- and GABA-enriched connectivity between ASD and neurotypicals with mean map and AAL3 parcellations. The two-panel figure illustrates diagnosis-related differences in receptor-enriched functional connectivity across the seven Yeo-7 cortical networks, derived from mean GLU and GABA maps parcellated with the AAL3 atlas. (a) GLU-enriched connectivity and (b) GABA-enriched connectivity. Violin shapes show the permutation null distribution of ASD-versus-NT adjusted β coefficients; gray horizontal lines indicate the 95% permutation null interval, and black horizontal lines indicate the observed covariate-adjusted ASD-versus-NT regression coefficient (β). Asterisks denote statistically significant group differences after false discovery rate (FDR) correction (q < 0.05). Negative β values indicate lower receptor-enriched connectivity in ASD compared with neurotypicals. GLU-enriched connectivity showed significant reductions across all seven cortical networks, whereas GABA-enriched connectivity showed significant reductions in the SMN, DAN, VAN, LIM, and FPN networks.

### 1.6 Robustness Analyses of the Glutamate–GABA Spatial Correspondence: Methods

These analyses supplement the BrainSMASH spatial-correspondence analysis described in Section 2.4 of the main manuscript, which summarises them briefly; the full procedures are given here and their results are reported in main-text Section 3.4 and Figure 5.

#### 1.6.1 Leave-One-ROI-Out and Cook’s Distance Influence Analyses

To assess whether the spatial correspondence between GLU- and GABA-enriched diagnosis-effect maps was disproportionately influenced by individual regions, Cook’s distance and leave-one-ROI-out analyses were conducted separately for cortical and subcortical parcels.

Cook’s distance was calculated from an OLS regression of GABA diagnosis coefficients on GLU diagnosis coefficients (Cook, 1977). Regions with Cook’s distance greater than (4/n), where (n) represents the number of ROIs in the corresponding regional set, were flagged as potentially influential. Leave-one-ROI-out analyses were conducted by sequentially excluding each ROI and recalculating the Pearson correlation between the remaining GLU and GABA diagnosis coefficients. Regions producing correlations that deviated by more than two standard deviations from the mean leave-one-ROI-out correlation were additionally flagged.

#### 1.6.2 Cross-Cohort Replication and Subject-Level Bootstrap

To assess the consistency of GLU–GABA spatial correspondence across cohorts, analyses were repeated separately in ABIDE-I ((n = 664); 328 ASD and 336 NT) and ABIDE-II ((n = 302); 155 ASD and 147 NT). Cohort membership was determined from acquisition-site identifiers. Diagnosis-related FC coefficients were estimated separately within each cohort using the same regression specification, adjusting for age and sex. Pearson correlations between GLU and GABA diagnosis-effect maps were calculated separately for cortical and subcortical parcels. Statistical significance was assessed using 5,000 BrainSMASH surrogate maps with a fixed random seed of 42.

The uncertainty of the pooled GLU–GABA diagnosis-effect correlation across all 454 ROIs was additionally assessed using participant-level bootstrap resampling with replacement (10,000 iterations; random seed = 0). Diagnosis-effect maps were re-estimated for each bootstrap sample, and Pearson correlations were recalculated across the pooled cortical and subcortical ROIs. Percentile-based 95% confidence intervals were obtained from the 2.5th and 97.5th percentiles of the bootstrap distribution.

#### 1.6.3 Leave-One-Site-Out Validation

To evaluate whether the observed spatial correspondence was disproportionately influenced by individual acquisition sites, leave-one-site-out validation was performed across the 34 acquisition sites represented in the matched cohort. Participants from each site were sequentially excluded, and GLU- and GABA-enriched diagnosis-effect maps were re-estimated using OLS regression adjusted for age and sex. Pearson correlations were recalculated separately across cortical and subcortical parcels, with statistical significance assessed using 5,000 BrainSMASH surrogate maps for each iteration. The resulting correlations and spatial-null p-values were compared with those obtained from the complete matched cohort to evaluate the stability of the observed spatial correspondence across site exclusions.

### 1.7 Pathway-Level Results of the FIQ Mediation Analyses

The following paragraphs give the pathway-level results summarised in main-text Section 3.6 and main-text Figure 6. All analyses are exploratory and uncorrected for multiple comparisons.

In the GLU→GLU model, hippocampal glutamate connectivity mediated the association between cortical SMN glutamate connectivity and FIQ. The indirect effect was positive (a×b = 20.708, 95% bootstrap CI = 8.353–33.737). Cortical SMN connectivity was positively associated with hippocampal connectivity (path a = 0.4768, p < 0.001), which was in turn positively associated with FIQ (path b = 43.4312, p = 0.0027). This pathway was classified as partial mediation.

In the GLU→GABA model, three SMN-related pathways involved the hippocampus, putamen, and thalamus. The hippocampal pathway showed a positive indirect effect (a×b = 13.199, 95% CI = 1.218–27.298; path a = 0.3692, p < 0.001; path b = 35.7458, p = 0.0126). In contrast, the putamen and thalamus pathways showed negative indirect effects (putamen: a×b = −6.125, 95% CI = −12.502 to −0.916; thalamus: a×b = −5.792, 95% CI = −12.107 to −0.870). For both pathways, cortical SMN GLU connectivity was positively associated with the corresponding subcortical GABA connectivity, whereas the mediator was negatively associated with FIQ (putamen: path b = −22.7842, p = 0.0209; thalamus: path b = −30.8724, p = 0.0145).

In the GABA→GLU model, one SMN-related pathway was identified, with hippocampal GLU connectivity mediating the association between cortical SMN GABA connectivity and FIQ. This pathway showed a positive indirect effect (a×b = 13.833, 95% CI = 5.017–24.073), supported by positive associations between cortical SMN GABA connectivity and hippocampal GLU connectivity (path a = 0.3505, p < 0.001) and between hippocampal GLU connectivity and FIQ (path b = 39.4657, p = 0.0029).

The GABA→GABA model revealed two further SMN-related pathways. The hippocampal pathway showed a positive indirect effect (a×b = 27.510, 95% CI = 10.927–45.720; path a = 0.4665, p < 0.001; path b = 58.9749, p = 0.0001). Conversely, the thalamic pathway showed a negative indirect effect (a×b = −5.196, 95% CI = −11.403 to −0.201), with a positive association between cortical SMN connectivity and thalamic GABA connectivity (path a = 0.1909, p < 0.001) and a negative association between thalamic GABA connectivity and FIQ (path b = −27.2261, p = 0.0298). Thus, the direction of the indirect association varied by receptor combination and subcortical mediator, with positive effects observed through the hippocampus and negative effects through the putamen and thalamus.

Beyond the SMN, significant pathways involved the visual, dorsal attention, salience/ventral attention, limbic, control, and default networks. In the GLU→GLU model, additional pathways involved hippocampal and amygdala connectivity. The GLU→GABA pathways predominantly involved the caudate, putamen, and thalamus, whereas the GABA→GLU pathways involved the hippocampus and amygdala. In the GABA→GABA model, additional pathways involved the caudate, putamen, and thalamus, including a pathway linking the visual network to the thalamus. No significant pathways involving the pallidum or accumbens were identified.

### 1.8 Exploratory Mediation Analyses of ADOS Total in ASD

To examine statistical indirect associations between cortical network connectivity and autism symptom severity through subcortical receptor-enriched functional connectivity, we conducted four complementary mediation analyses using the Schaefer-400 cortical atlas and Tian-S4 subcortical atlas. The seven Yeo-7 cortical networks were specified as predictors, the seven subcortical regions as mediators, and the Autism Diagnostic Observation Schedule total score (ADOS total) as the outcome. Analyses were restricted to participants with ASD and available ADOS total scores (n = 308), with age at scan, sex and mean framewise displacement (FD) included as covariates. The four models examined glutamate-to-glutamate (GLU→GLU), glutamate-to-GABA (GLU→GABA), GABA-to-glutamate (GABA→GLU), and GABA-to-GABA (GABA→GABA) pathways. Indirect effects were estimated using 10,000 bootstrap samples. Following the prespecified exploratory criterion, pathways were considered nominally significant when paths a and b had uncorrected p-values < 0.05 and the 95% bootstrap confidence interval (CI) of the indirect effect excluded zero. No multiple-comparison correction was applied across the 196 pathways tested.

A total of 29 pathways met these nominal significance criteria. All involved either the amygdala (17 pathways) or hippocampus (12 pathways); no significant pathways involved the caudate, putamen, pallidum, accumbens or thalamus. The salience/ventral attention network (SAL/VAN) contributed the largest number of significant pathways (seven), followed by the control network (six) and default mode network (DMN; five). No significant pathways involved the somatomotor network (SMN). All 29 indirect effects were negative, reflecting positive associations between cortical and subcortical connectivity (path a) and negative associations between subcortical connectivity and ADOS total, conditional on the cortical predictor and covariates (path b). Thus, within these statistical models, higher amygdala or hippocampal connectivity was associated with lower ADOS total scores after accounting for the corresponding cortical connectivity measure and covariates. The complete path estimates and indirect effects are reported in Table S1.

In the GLU→GLU model, eight pathways met the nominal significance criteria: five involved hippocampal GLU connectivity (visual, dorsal attention, SAL/VAN, control and DMN networks), and three involved amygdala GLU connectivity (dorsal attention, SAL/VAN and control networks). The largest-magnitude negative indirect effect was observed for the DMN–hippocampus pathway (a×b = −7.011, 95% CI [−14.086, −0.607]), with a positive association between cortical DMN connectivity and hippocampal connectivity (path a = 0.6333, p < 0.001) and a negative association between hippocampal connectivity and ADOS total (path b = −11.0697, p = 0.0353). The SAL/VAN–hippocampus pathway also showed a negative indirect effect (a×b = −4.718, 95% CI [−8.796, −1.032]; path a = 0.3877, p < 0.001; path b = −12.1704, p = 0.0100). A similar pattern was observed for the SAL/VAN–amygdala pathway (a×b = −4.221, 95% CI [−8.237, −0.892]; path b = −11.5311, p = 0.0157).

In the GLU→GABA model, eight pathways met the nominal significance criteria: six involved amygdala GABA connectivity (visual, dorsal attention, SAL/VAN, limbic, control and DMN networks), and two involved hippocampal GABA connectivity (SAL/VAN and control networks). The limbic–amygdala pathway showed the largest-magnitude negative indirect effect in this model (a×b = −6.160, 95% CI [−12.966, −0.653]; path a = 0.6692, p < 0.001; path b = −9.2049, p = 0.0495). The SAL/VAN–amygdala pathway also showed a negative indirect effect (a×b = −2.764, 95% CI [−5.980, −0.478]; path a = 0.2496, p < 0.001; path b = −11.0741, p = 0.0165).

The two hippocampal pathways had smaller-magnitude indirect effects, with confidence intervals approaching zero (SAL/VAN: a×b = −2.181, 95% CI [−4.924, −0.070]; control: a×b = −2.864, 95% CI [−6.130, −0.070]).

In the GABA→GLU model, eight pathways met the nominal significance criteria: five involved hippocampal GLU connectivity (visual, SAL/VAN, limbic, control and DMN networks), and three involved amygdala GLU connectivity (SAL/VAN, limbic and DMN networks). The limbic–hippocampus pathway showed the largest-magnitude negative indirect effect (a×b = −4.429, 95% CI [−10.136, −0.381]; path a = 0.4603, p < 0.001; path b = −9.6217, p = 0.0328). The DMN–hippocampus pathway showed a similar pattern (a×b = −2.730, 95% CI [−6.056, −0.383]; path a = 0.2681, p < 0.001; path b = −10.1851, p = 0.0256). The SAL/VAN–amygdala pathway had an indirect-effect confidence interval with an upper bound very close to zero (a×b = −1.421, 95% CI [−3.514, approximately 0]).

The GABA→GABA model identified five nominally significant pathways, all involving amygdala GABA connectivity (dorsal attention, SAL/VAN, limbic, control and DMN networks). The limbic–amygdala pathway showed the largest-magnitude negative indirect effect across all four models (a×b = −16.458, 95% CI [−30.876, −2.433]), with a positive association between cortical limbic GABA connectivity and amygdala GABA connectivity (path a = 1.3739, p < 0.001) and a negative association between amygdala connectivity and ADOS total (path b = −11.9790, p = 0.0354). The SAL/VAN–amygdala (a×b = −4.764, 95% CI [−8.847, −1.149]; path b = −11.8241, p = 0.0157) and DMN–amygdala (a×b = −5.919, 95% CI [−11.306, −1.212]; path b = −11.7478, p = 0.0216) pathways showed similar directions of association. The indirect effects and their 95% bootstrap CIs for all 29 pathways are shown in Figure S7.

In several pathways, the direct effect (c′) was opposite in sign to the indirect effect, indicating inconsistent mediation patterns. For example, in the GLU→GLU SAL/VAN–hippocampus pathway, the total effect was positive (c = 1.557), whereas the direct effect was larger after accounting for the mediator (c′ = 6.275). A similar pattern was observed for the GABA→GABA limbic–amygdala pathway, in which the total effect was negative (c = −9.721), whereas the direct effect was positive (c′ = 6.737).

Collectively, these exploratory analyses identified 29 nominally significant cortical–subcortical indirect associations with ADOS total in ASD. The identified pathways involved exclusively the hippocampus and amygdala, with SAL/VAN contributing the largest number of pathways across the four receptor combinations. However, these findings were not corrected for multiple comparisons and should therefore be interpreted cautiously. Given the cross-sectional design, the indirect effects represent statistical associations and do not establish causal mediation.

**Table S1.** Nominally significant mediation pathways for ADOS total in ASD (n = 308). Path a: cortical network → subcortical mediator; path b: subcortical mediator → ADOS total adjusted for the cortical predictor; c: total effect; c′: direct effect; a×b: indirect effect with 95% bootstrap CI (10,000 resamples). All p-values are uncorrected.

| **Model** | **Cortical network** | **Subcortical mediator** | **Path a** | **p (a)** | **Path b** | **p (b)** | **c** | **c′** | **a×b [95% CI]** |
|---|---|---|---|---|---|---|---|---|---|
| GLU→GLU | Visual | Hippocampus | 0.4517 | < 0.001 | -10.1301 | 0.0460 | -4.509 | 0.066 | -4.576 [-9.183, -0.390] |
| GLU→GLU | Dorsal attention | Amygdala | 0.2532 | < 0.001 | -9.1908 | 0.0486 | -3.965 | -1.638 | -2.328 [-5.163, -0.120] |
| GLU→GLU | Dorsal attention | Hippocampus | 0.3042 | < 0.001 | -9.7535 | 0.0366 | -3.965 | -0.998 | -2.967 [-5.980, -0.185] |
| GLU→GLU | SAL/VAN | Amygdala | 0.3661 | < 0.001 | -11.5311 | 0.0157 | 1.557 | 5.779 | -4.221 [-8.236, -0.892] |
| GLU→GLU | SAL/VAN | Hippocampus | 0.3877 | < 0.001 | -12.1704 | 0.0100 | 1.557 | 6.275 | -4.718 [-8.796, -1.032] |
| GLU→GLU | Control | Amygdala | 0.2534 | < 0.001 | -10.1988 | 0.0269 | 0.013 | 2.597 | -2.585 [-5.689, -0.363] |
| GLU→GLU | Control | Hippocampus | 0.3609 | < 0.001 | -11.2369 | 0.0159 | 0.013 | 4.067 | -4.055 [-7.947, -0.745] |
| GLU→GLU | DMN | Hippocampus | 0.6333 | < 0.001 | -11.0697 | 0.0353 | -4.916 | 2.095 | -7.011 [-14.086, -0.607] |
| GLU→GABA | Visual | Amygdala | 0.2675 | < 0.001 | -9.4718 | 0.0438 | -4.509 | -1.976 | -2.534 [-5.254, -0.307] |
| GLU→GABA | Dorsal attention | Amygdala | 0.2739 | < 0.001 | -9.7080 | 0.0388 | -3.965 | -1.306 | -2.659 [-5.798, -0.317] |
| GLU→GABA | SAL/VAN | Amygdala | 0.2496 | < 0.001 | -11.0741 | 0.0165 | 1.557 | 4.321 | -2.764 [-5.980, -0.478] |
| GLU→GABA | SAL/VAN | Hippocampus | 0.2202 | < 0.001 | -9.9047 | 0.0396 | 1.557 | 3.738 | -2.181 [-4.924, -0.070] |
| GLU→GABA | Limbic | Amygdala | 0.6692 | < 0.001 | -9.2049 | 0.0495 | -13.492 | -7.333 | -6.160 [-12.966, -0.653] |
| GLU→GABA | Control | Amygdala | 0.2185 | < 0.001 | -10.5299 | 0.0215 | 0.013 | 2.314 | -2.301 [-5.652, -0.227] |
| GLU→GABA | Control | Hippocampus | 0.2908 | < 0.001 | -9.8468 | 0.0438 | 0.013 | 2.876 | -2.864 [-6.130, -0.070] |
| GLU→GABA | DMN | Amygdala | 0.2844 | < 0.001 | -9.6545 | 0.0372 | -4.916 | -2.170 | -2.746 [-5.973, -0.371] |
| GABA→GLU | Visual | Hippocampus | 0.1340 | 0.0046 | -9.1713 | 0.0399 | -5.962 | -4.733 | -1.229 [-2.824, -0.040] |
| GABA→GLU | SAL/VAN | Amygdala | 0.1448 | 0.0127 | -9.8112 | 0.0305 | -0.421 | 1.000 | -1.421 [-3.514, -0.000] |
| GABA→GLU | SAL/VAN | Hippocampus | 0.1984 | < 0.001 | -10.4009 | 0.0209 | -0.421 | 1.642 | -2.063 [-4.533, -0.243] |
| GABA→GLU | Limbic | Amygdala | 0.4108 | 0.0013 | -9.1821 | 0.0441 | -9.721 | -5.949 | -3.772 [-9.221, -0.142] |
| GABA→GLU | Limbic | Hippocampus | 0.4603 | < 0.001 | -9.6217 | 0.0328 | -9.721 | -5.292 | -4.429 [-10.136, -0.381] |
| GABA→GLU | Control | Hippocampus | 0.1787 | 0.0057 | -10.1838 | 0.0229 | -1.180 | 0.640 | -1.820 [-4.273, -0.151] |
| GABA→GLU | DMN | Amygdala | 0.1682 | 0.0052 | -9.5597 | 0.0355 | -2.343 | -0.735 | -1.608 [-4.099, -0.063] |
| GABA→GLU | DMN | Hippocampus | 0.2681 | < 0.001 | -10.1851 | 0.0256 | -2.343 | 0.388 | -2.730 [-6.056, -0.383] |
| GABA→GABA | Dorsal attention | Amygdala | 0.2970 | < 0.001 | -9.9704 | 0.0357 | -3.394 | -0.433 | -2.962 [-6.149, -0.320] |
| GABA→GABA | SAL/VAN | Amygdala | 0.4029 | < 0.001 | -11.8241 | 0.0157 | -0.421 | 4.343 | -4.764 [-8.847, -1.149] |
| GABA→GABA | Limbic | Amygdala | 1.3739 | < 0.001 | -11.9790 | 0.0354 | -9.721 | 6.737 | -16.458 [-30.876, -2.433] |
| GABA→GABA | Control | Amygdala | 0.3503 | < 0.001 | -10.8659 | 0.0217 | -1.180 | 2.627 | -3.807 [-7.536, -0.749] |
| GABA→GABA | DMN | Amygdala | 0.5038 | < 0.001 | -11.7478 | 0.0216 | -2.343 | 3.576 | -5.919 [-11.306, -1.212] |

**Figure S7.**
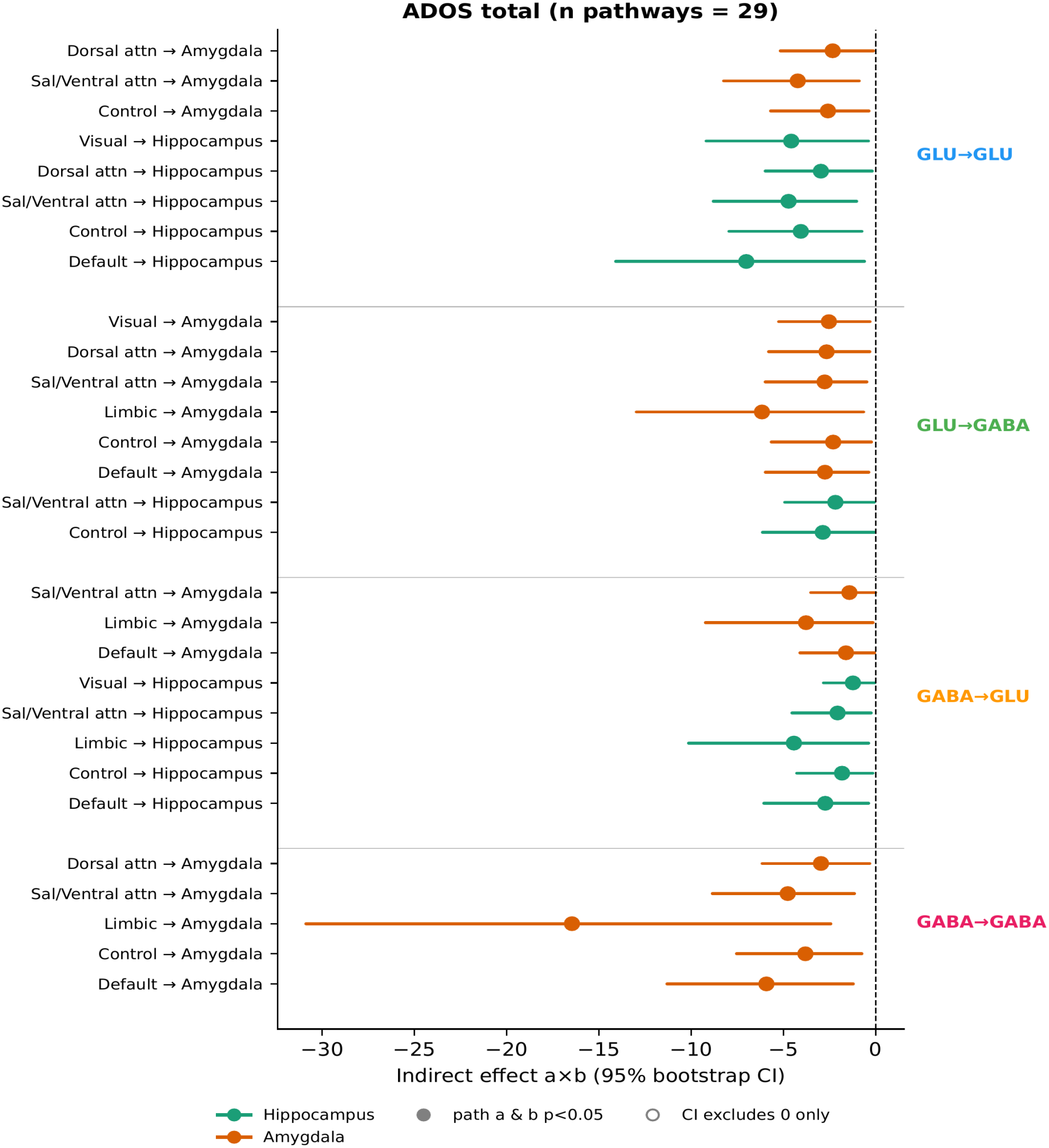
Indirect associations between cortical network connectivity and ADOS total through subcortical mediators in ASD (n = 308). Points represent the estimated indirect effects (a×b), and horizontal lines indicate the corresponding 95% bootstrap confidence intervals (10,000 resamples) for the 29 nominally significant pathways. Pathways are grouped by receptor-combination model (GLU→GLU, GLU→GABA, GABA→GLU and GABA→GABA) and coloured according to the subcortical mediator (hippocampus or amygdala). All displayed pathways met the prespecified exploratory significance criteria of uncorrected p < 0.05 for paths a and b and a 95% bootstrap confidence interval for the indirect effect excluding zero. No multiple-comparison correction was applied.

### 1.9 Additional Methodological Detail Moved from the Main Text

This section gives implementation detail that was condensed in Section 2 of the main manuscript. It does not alter any analysis.

#### 1.9.1 Cohort construction and preprocessing

The initial study-specific pool comprised 2,119 participants (1,013 ASD, 1,106 NT): 539 ASD and 573 NT from ABIDE-I and 474 ASD and 533 NT from ABIDE-II. Participants without records in the processed functional-connectivity datasets were excluded, leaving 1,565 (780 ASD, 785 NT), comprising 403 ASD and 468 NT from ABIDE-I and 377 ASD and 317 NT from ABIDE-II. After motion-based quality control (mean framewise displacement ≤ 0.20 mm), the quality-control cohort comprised 1,150 participants (528 ASD, 622 NT), including 351 ASD and 429 NT from ABIDE-I and 177 ASD and 193 NT from ABIDE-II (main-text Table 1). Both releases were processed with the same C-PAC configuration (version 1.8.7.dev1), and the reg-defaultNoGSR output was used for all analyses. Mean Power framewise displacement was extracted from the C-PAC motion summary files for both releases using the same procedure; because the exclusion threshold was applied to the scan-level mean, all volumes were retained for REACT without scrubbing or censoring. No additional temporal filtering, spatial smoothing or confound regression was applied before REACT, and voxelwise time series were standardised as described in Section 2.2 of the main manuscript.

#### 1.9.2 REACT implementation

The analysis mask was the MNI152 brain mask distributed with Nilearn (version 0.14.1; nilearn.datasets.load_mni152_brain_mask), resampled to each participant’s functional grid with nearest-neighbour interpolation. The native mask had 1-mm isotropic resolution (197 × 233 × 189 voxels); after resampling to the 3-mm functional grid (61 × 73 × 61 voxels) it contained 69,809 voxels, of which 63,580 had finite BOLD values and non-zero temporal variance in a representative participant. Both PET templates had a native resolution of 1 mm (mGluR5: 181 × 217 × 181 voxels; GABA-A: 182 × 218 × 182 voxels) and very different intensity scales (mGluR5: approximately −0.23 to 1.40; GABA-A: approximately −62 to 1,223). Each template was resampled to the functional grid with Nilearn’s resample_to_img (third-order spline, image affine only, without nonlinear registration). Template values at voxels with finite values and non-zero temporal variance in the corresponding BOLD signal were standardised to zero mean and unit variance with the sample standard deviation (ddof = 1), and the BOLD time series were standardised in the same way; no other rescaling was applied. Participants would have been excluded if no valid voxels remained or the estimated receptor-enriched time series had a standard deviation below 10⁻⁶. Coefficients were reconstructed into three-dimensional maps, with voxels outside the valid mask set to zero, and saved with the affine of the participant’s functional image. The same implementation was applied independently to both templates.

#### 1.9.3 AAL3 parcellation and assignment to Yeo networks

The AAL3 atlas was resampled to each participant’s connectivity-map space with nearest-neighbour interpolation, and mean receptor-enriched connectivity was extracted from each non-empty region. To match the primary parcellation, AAL3 regions were assigned to the seven Yeo networks by spatial overlap: the volumetric Yeo-7 atlas (nilearn.datasets.fetch_atlas_yeo_2011, thick cortical mask) was resampled to the AAL3 grid (2-mm isotropic; 91 × 109 × 91 voxels) with nearest-neighbour interpolation, and each region was assigned to the network with the greatest voxelwise overlap, excluding voxels outside the Yeo cortical mask. Regions with no overlap were left unassigned; no minimum-overlap threshold was applied, and ties were resolved in favour of the lowest-numbered network. Of 166 non-empty AAL3 regions, 102 were assigned to a Yeo network and 64 remained unassigned. The assigned regions included 16 non-neocortical regions (bilateral hippocampus, bilateral amygdala, right putamen, bilateral nucleus accumbens and nine cerebellar regions); these were retained, and their assignments reflect spatial overlap rather than functional-network membership. For subcortical analyses, seven bilateral structures (hippocampus, amygdala, caudate, putamen, pallidum, nucleus accumbens, thalamus) were defined by averaging left- and right-hemisphere AAL3 regions. Regional extraction preceded harmonisation because NeuroComBat requires tabular feature matrices.

#### 1.9.4 Harmonisation and matching

NeuroComBat uses empirical Bayes estimation to remove batch-related variation while retaining specified biological covariates. Acquisition site was the batch variable; age was modelled continuously and sex and diagnosis as categorical variables. Before harmonisation, regional values were converted to numeric format and infinite values treated as missing. The matching caliper (0.36) was specific to the present procedure and was not derived from propensity-score caliper recommendations. In addition to the variables in main-text Table 2, FIQ availability, FIQ scores, site counts and cohort distributions were summarised to characterise the matched sample.

